# Discovery of a new thermotolerant cyanobacterial bioresource from Peneda-Gerês National Park: antioxidant and UV-B defense traits of *Microseira calyptrata sp. nov*

**DOI:** 10.64898/2026.12.04.771441

**Authors:** Beatriz Soares, Guilherme Scotta Hentschke, Flávio Oliveira, Janaína Morone, Ana Duarte, Rúben Luz, Vitor Gonçalves, Vitor Vasconcelos, Graciliana Lopes

**Affiliations:** CIIMAR/CIMAR LA, Interdisciplinary Centre of Marine and Environmental Research, Universityof Porto, Terminal de Cruzeiros do Porto de Leixões, Av. General Norton de Matos s/n, 4450-208 Matosinhos, Portugal; Department of Biology, Faculty of Sciences, University of Porto, Rua do Campo Alegre 1021, 4169-007 Porto, Portugal; CIBIO, Centro de Investigação em Biodiversidade e Recursos Genéticos, InBIO Laboratório Associado, BIOPOLIS Program in Genomics, Biodiversity and Land Planning, UNESCO Chair—Land Within Sea: Biodiversity & Sustainability in Atlantic Islands, Universidade dos Açores, 9500-321, Ponta Delgada, Portugal; University of the Azores, Faculty of Sciences and Technology, Rua da Mãe de Deus, 9500-321 Ponta Delgada, Portugal

**Keywords:** Bioresource discovery, Carotenoids, Phycobiliproteins, Free radicals scavenging, Biosynthetic gene clusters

## Abstract

Thermal springs are unique ecosystems harboring adapted microorganisms with significant biotechnological relevance. This study describes *Microseira calyptrata* sp. nov. LEGE 241717, a novel thermotolerant cyanobacterium discovered in thermal waters (>40°C) in the Peneda-Gerês National Park, Portugal. A polyphasic approach—incorporating morphology, 16S rRNA phylogeny, phylogenomics, ITS secondary structures, MALDI-TOF mass spectrometry, and scanning electron microscopy—unequivocally established this new taxon. PCR screening and genomic mining confirmed the absence of cyanotoxin genes, while in vitro assays on human epidermal keratinocytes demonstrated high biocompatibility. Biochemical profiling revealed a robust secondary metabolome. The acetonic fraction featured a lipid-soluble shield dominated by chlorophyll *a*, β-carotene, and zeaxanthin. Simultaneously, the aqueous fraction accumulated massive phycobiliprotein levels (206.60 µg mg⁻¹ dry fraction (DF)), predominantly phycoerythrin (104.41 µg mg⁻¹ DF). Both fractions exhibited complementary physiological antioxidant activities: the aqueous extract neutralized superoxide anion (EC_50_=91.15 µg mL⁻¹) and hydroxyl radicals (EC_50_=224.61 µg mL⁻¹), whereas the acetonic fraction selectively scavenged nitric oxide (EC_50_=88.11 µg mL⁻¹). Furthermore, antiSMASH analysis mapped 13 biosynthetic gene clusters, highlighting a rich repertoire of structurally unique metabolites. Together, its multi-targeted radical scavenging capacity and inherent safety position *M. calyptrata* sp. nov. as a highly promising biological resource for sustainable biotechnological applications.

**Highlights:**

- New thermotolerant Microseira calyptrata isolated from a thermal spring.
- Genomic screening confirms safety by the absence of cyanotoxin genes.
- Aqueous fraction yields high phycoerythrin and scavenges ROS effectively.
- Proteomics reveals an exclusive Microseira signature for pigment synthesis.
- Genomic mining mapped 13 BGCs with high potential for novel bioproducts.

## 1. Introduction

Cyanobacteria, also known as blue-green algae, belong to the domain *Bacteria* and are Gram-negative prokaryotes that perform oxygenic photosynthesis, using water as an electron donor and carbon dioxide as a carbon source [1]. They constitute one of the most versatile and ecologically significant microbial groups on the planet, playing structural roles in both aquatic and terrestrial ecosystems, while contributing to the regulation of essential biogeochemical cycles [2]. Fully exploring their biotechnological potential requires a precise understanding of their diversity. Historically, cyanobacteria were classified solely by visible phenotypic traits [3]. This paradigm was revolutionized by Komárek et al. (2014) [3], who developed a polyphasic approach combining 16S rRNA phylogeny, 31 conserved proteins, and morpho-ultrastructural data. Recently, genomic and polyphasic revisions by Strunecký et al., (2023) [4] further refined this classification, expanding the system to 20 orders and allowing the robust resolution of traditionally complex genera.

The practical utility of this polyphasic framework is best demonstrated by the resolution of inconsistencies in complex lineages. For instance, Mcgregor & Sendall, (2015) [5] investigated populations of *Lyngbya wollei* (Farlow ex Gomont) Speziale & Dyck (*Oscillatoriales*) in Australia that produced the cyanotoxin cylindrospermopsin (CYN) and a deoxy-CYN analog, contrasting with U.S. populations known to produce saxitoxins. Phylogenetic analysis revealed these strains shared less than 92% genetic identity with other Lyngbya species. Since the strain was situated in a distinct evolutionary clade, the genus *Microseira* G. B. McGregor & Sendall was proposed, and the species was officially named *M. wollei* (Farlow ex Gomont) G.B.McGregor & Sendall ex Kenins, becoming the type species of the genus. Morphologically, *Microseira* is characterized by long isopolar filaments, sheaths that may turn yellowish with aging, and discoid cells significantly wider than long. Later, Geng et al., (2021) [6] described a new strain, confirming it through a polyphasic approach as *M. minor* R.Z.Geng & G.L.Yu (2021). A crucial distinction of this species relates to its toxicological safety; unlike the saxitoxin-producing *M. wollei*, *M. minor* lacks the genes for microcystin, CYN, saxitoxin, and anatoxin-a. Morphologically, *M. minor* also differs by exhibiting narrower trichomes and lacking false branching.

Beyond their complex taxonomy, the global biotechnological interest in cyanobacteria is strongly fueled by their remarkable evolutionary adaptation to extreme environments. Thermal springs represent highly challenging habitats characterized by the synergistic co-stress of elevated temperatures (>40°C) and intense solar irradiance [7]. This thermal and irradiative stress accelerates the generation of light-induced reactive species, disrupting cellular homeostasis through the continuous production of reactive oxygen and nitrogen species (ROS/RNS), specifically superoxide anion radicals (O_2_^•-^) and nitric oxide (^•^NO) [8,9]. The interaction between these species leads to the formation of peroxynitrite, a potent agent that induces DNA breaks, inactivates antioxidant enzymes, and drives photo-aging in biological tissues [9].

To survive these extreme conditions, thermophilic cyanobacteria upregulate a highly resilient secondary metabolome [10]. Their defense system includes water-soluble sunscreens, such as mycosporine-like amino acids (MAAs), which optimize cellular tolerance by absorbing harmful UV radiation [11]. Furthermore, they utilize highly antioxidant water-soluble phycobiliproteins, namely phycocyanin, phycoerythrin, and allophycocyanin, which possess potent free radical scavenging capabilities [12]. Complementing this hydrophilic shield, cyanobacteria accumulate lipid-soluble carotenoids (e.g., β-carotene, zeaxanthin) that prevent oxidative damage by quenching singlet oxygen and dissipating excess energy within the cell membrane [13]. This synchronized defense makes them premier bioresources for the dermocosmetic industry [14].

Despite these global taxonomic and biotechnological advances, specific regional ecosystems remain understudied. In Portugal, studies on macroscopic flora and fauna are abundant, but microbial diversity remains poorly explored. Nonetheless, research in freshwater and thermal habitats has already revealed a high diversity of microbial genera [15,16]. The Peneda-Gerês National Park (PNPG) offers particularly favorable conditions for diverse microbial communities due to its biogeographical position at the transition between Atlantic and Mediterranean zones [17]. Despite this, no published study characterizes the taxonomic, phylogenetic, or chemical diversity of cyanobacteria in the park; the few existing records only indicate the morphological characteristics of some species found in PNPG without genetic background [18,19]. This scarcity of studies suggests that these environments may harbor previously unidentified strains with significant biotechnological relevance. This work contributes to addressing this issue by characterizing a new cyanobacteria species isolated from thermal waters in PGNP and evaluating its bioactive potential.

## 2. Methods

### 2.1. Sampling and cultivation

The strain LEGE 241717 was isolated by micromanipulation from a biofilm growing on a rock, in thermal water above 40°C, Rio Caldo, Peneda-Gerês National Park (41.86250° N, 8.10654° W). After isolation, the culture was incorporated into CIIMAR’s Blue Biotechnology and Ecotoxicology Culture Collection (LEGE-CC). Large-scale biomass (4 L) was cultured in Z8 medium [20] under constant aeration at (21°C ± 2°C) in CIIMAR’s aquatic organism facility (BOGA), with a photoperiod of 16:8 h (light/dark cycle) and light intensity of 10–30 μmol photons m^−2^ s^−1^ (AsenseTek Lighting Passport, Biosystems, United Kingdom) using fluorescent light (Acardia, United Kingdom). Biomass was harvested via filtration (pore size 20μm), frozen, and freeze-dried (LyoQuest, Telstar, Barcelona, Spain; 0.1 mbar, condenser at −47°C) prior to extraction.

### 2.2. Morphological analysis and scanning electron microscopy (SEM)

Morphological characterization and cell measurements (n=20–30) were performed using a light microscope (Leica DMLB) equipped with the analysis software LEICA Enersight, applying a China ink staining technique for sheath visualization. For SEM topography, biomass was fixed in 2% glutaraldehyde (for electron microscopy, VWR BDH Chemicals, Prague, Czech Republic) prepared in sodium cacodylate buffer at 50 mM, pH 7.4 (Electron Microscopy Sciences, PA, USA) for 12 hours at 4°C. Samples were dehydrated in a graded ethanol series (Ethanol Absolute, Molecular Biology Grade, Fisher BioReagents, Loughborough, United Kingdom), centrifuged (Micro Star 17R, VWR, Radnor, PA, USA), and preserved via critical-point drying (CPD 7501, Polaron Range, Warsaw, Poland). Samples were coated with a gold/palladium (Au/Pd) thin film using the SPI Module Sputter Coater. Analyses were performed using a high-resolution Environmental Scanning Electron Microscope (FEI Quanta 400 FEG ESEM/EDAX Genesis X4M) at 15kV, operated with SEM software version 4.1.10.2127, employing both the Everhart–Thornley detector (ETD) and Backscattered Electron Detector (BSED).

### 2.3. DNA extraction and phylogenetic analysis

Total genomic DNA (gDNA) was extracted using the PureLink Genomic DNA kit (Invitrogen, Waltham, Massachusetts, USA). The 16S rRNA gene and ITS region were amplified using specific primers 27SF [21] and 23SR [22]. Amplicons were excised [23], purified using the NZYGelpure kit (Nzytech, Portugal), and sequenced by Sanger dideoxy sequencing at GATC Biotech (Ebersberg, Germany) with primers 359 F and 781 R [24], 1494 R and 27SF [21], 23SR [22], and 1114 F [25]. Sequences were assembled using Geneious Prime 2023.2.1 software (Biomatters Ltd, Auckland, New Zealand) and deposited in GenBank (National Center for Biotechnology Information, NCBI).

Phylogenetic trees were constructed from an 83-sequence alignment generated by MAFFT [26] using *Gloeobacter violaceus* PCC 8105 (AF132791) as outgroup. The GTR+G+I evolutionary model and p-distances were determined using MEGA11: Molecular Evolutionary Genetics Analysis version 11 [27]. Trees were generated using IQ-Tree online version v1.6.12 [28] (1000 bootstraps) and MrBayes [29] in Cipres Gateway [30] and visualized using FigTree v1.4.4 (http://tree.bio.ed.ac.uk/software/figtree). ITS secondary structures were folded using MFOLD [31], according to Lukesova et al., (2009) [32].

For phylogenomics, Illumina sequencing reads were assembled using FastQC v0.12.1, Fastp v1.0.1, and SPAdes v4.2.0. Binning was performed using CONCOCT v1.1.0, and bin quality was assessed using BUSCO v6.0.0 (Cyanobacteriota_odb12.2025-05-14), GUNC v1.0.6 and CheckM2 v1.1.0. Protein-coding sequences of 140 selected genomes were predicted using Prodigal v2.6.3, and orthologous groups identified via OrthoFinder v3.1.5. Concatenated alignments (MAFFT) were analyzed with ModelFinder to select the LG +F +I +G4 model, and phylogenies inferred using IQ-TREE v3.1.3 (1000 ultrafast bootstraps). Gene concordance factors were calculated using IQ-TREE v3.1.5, and pairwise Average Nucleotide Identity (ANI) was plotted via ANIclustermap v2.0.1.

### 2.4. MALDI-TOF Mass Spectrometry

Biomass (∼0.01 g) was washed with ultrapure water, extracted twice with acetone (13,000 g, 10 min), and dried completely. Pellets were resuspended in 30 µL of 70% formic acid and 30 µL of acetonitrile. Following centrifugation, 1 µL of the supernatant was spotted in duplicate (n = 2) onto a MALDI target plate, dried using an MBT FAST™ Shuttle benchtop device, overlaid with α-cyano-4-hydroxycinnamic acid (HCCA) matrix, and allowed to dry again. Analyses were carried out using a MALDI Biotyper® Sirius system (Bruker Daltonics, Bremen, Germany) in positive ion mode over a mass-to-charge ratio (m/z) range of 2,000–20,000 Da. External calibration was performed using a Bacterial Test Standard (Bruker Daltonics, Bremen, Germany). Data acquisition and processing were conducted with flexControl 3.4 and flexAnalysis 3.4 (Bruker Daltonics).

### 2.5. Cyanotoxin-producing genes detection and genome mining

Toxin-encoding genes were screened via PCR: cylindrospermopsin (*cyrJ* fragment - 584 bp) with primers cynsulF and cylnamR (*Cylindrospermopsis raciborskii* LEGE 97047 as positive control); saxitoxin (*sxtI* fragment - 648 bp) with SXTA855F and SXTA1480R (*Aphanizomenon gracile* LMECYA 040); anatoxin (*anaC* fragment - 366 bp) with anaC-genF and anaC-genR (*Anabaena* sp. LEGE X-002); and microcystin (*mcyA* fragment - 472 bp) with MCHEPF and MCHEPR (*Microcystis aeruginosa* LEGE 00063). Genomic mining for biosynthetic clusters was conducted using the antiSMASH (version 8.0.4) platform and cross-validated via a BLASTP search on NCBI.

### 2.6. Biomass growing and targeted extraction

Freeze-dried biomass (2 g) was manually macerated and extracted with 30 mL of pure acetone using an ultrasound probe (BANDELIN Sonopuls HD 2070.2; MS72, amplitude 95%, no pulse) for 5 minutes in an ice bath. Samples were centrifuged at 10,000 rpm for 5 minutes at 4°C (Thermo Scientific™ HERAUS Megafuge™ 16R). This extraction process was repeated five times. The combined supernatant was dried under reduced pressure. The remaining pellet was sequentially re-extracted three times with distilled water under identical conditions. The filtrates were combined and freeze-dried (LyoQuest, Telstar, Barcelona, Spain; 0.1 mbar, condenser at −47°C).

### 2.7. Cytotoxicity to Human Keratinocytes (HaCaT)

The human keratinocyte cell line (HaCAT) (ATCC) was maintained in Dulbecco’s Modified Eagle Medium with high glucose (DMEM; Gibco - Massachusetts, USA), supplemented with 10% fetal bovine serum (FBS; Gibco), 1% Pen-Strep (penicillin–streptomycin, 100 UI mL−1 and 100 µg mL−1, respectively, Gibco), and 0.1% Amphotericin B (Gibco). Cell passages used TrypLE Express Enzyme (Gibco). Cells (2.5×10⁴ cells/mL) were seeded in 96-well plates, incubated for 24 h, and exposed to serial dilutions of the fractions (12.5–200 µg mL-1) for 24 and 48 h. Cytotoxicity was determined using the [3-(4,5-dimethylthiazol-2-yl)-2,5-diphenyltetrazolium] (MTT, 98%; Thermo Scientific) assay [33]. Absorbance was measured at 550 nm using a Synergy HT multi-detection microplate reader (BioTek, Bad Friedrichshall, Germany) equipped with Gen5™ software (version 2.0).

### 2.8. Chemical characterization

#### 2.8.1. Pigments profile by HPLC-PDA

The acetonic fraction (10 mg/mL) was analyzed on a Waters Alliance 2695 high-performance liquid chromatography (HPLC) equipped with a photodiode array (PDA) detector and Empower Chromatography software, version 2 (Waters Corporation, Milford, MA, USA). Separation was performed according to [34] using a YMC Carotenoid C30 (250 x 4.6mm, 5 μm) column maintained at 25°C with a column heater (Waters Corporation, Milford, CT, USA). The mobile phase utilized a methanol and methyl tert-butyl ether gradient (VWR Prolabo). Standards were obtained from commercial sources (Extrasynthese, Genay, France; Sigma-Aldrich, St. Louis, MO, USA; DHI, Hørsholm, Denmark). Results were expressed as micrograms per gram of dry fraction (µg g^-1^ DF).

The calibration curves and corresponding *r*² values for the analyzed carotenoids and chlorophyll *a* are presented in Table S1.

#### 2.8.2. Quantification of phycobiliproteins and chlorophylls

The aqueous fraction (0.5 mg mL^-1^) was analyzed by UV-Vis spectrophotometry. Phycobiliproteins (PBPs) - phycocyanin (PC), allophycocyanin (APC), and phycoerythrin (PE) - were quantified using the equations of Bennett & Bogorad, (1973) [35] with corrections proposed by Lauceri et al., (2018) [36]. Chlorophyll *a* and total chlorophylls were determined using equations from Ritchie, (2008) [37]. Results were expressed in µg mg^-1^ DF.

#### 2.8.3. Total Phenolic content

Total phenolic content (TPC) was measured via the Folin–Ciocalteu assay [38] using Folin–Ciocalteu reagent (Sigma-Aldrich, St. Louis, MO, USA). Absorbance was read at 725 nm on a Synergy HT multi-detection microplate reader (BioTek, Bad Friedrichshall, Germany) operated by GEN5™ software, with results expressed as milligrams of gallic acid (GA) equivalents (mg GAE g^-1^ DF).

#### 2.8.4. Total sugars

Total sugars were quantified by the phenol-sulphuric acid method adapted from [39], read at 490 nm on the Synergy HT multi-detection microplate reader (BioTek, Bad Friedrichshall, Germany) operated with Gen5™ software, and expressed as milligrams of glucose equivalents (mg GE g^-1^ DF).

### 2.9. Physiologic free radicals scavenging

#### 2.9.1. O_2_^•−^ Scavenging

Superoxide anion (O₂•⁻) scavenging was evaluated by the inhibition of nitro blue tetrazolium chloride (NBT) reduction induced by the non-enzymatic NADH/PMS system [40] using phosphate buffer (KH_2_PO_4_, 19 µM, pH 7.4). Absorbance and maximum velocity (V_max_) were recorded at 562 nm.

Absorbances were measured using a Synergy HT multi-detection microplate reader (BioTek, Bad Friedrichshall, Germany) operated with Gen5™ software. Half-maximal effective concentrations (EC₅₀) were calculated using GraphPad Prism® software (version 8.4.2 for Windows).

#### 2.9.2. ^•^NO Scavenging

Nitric oxide (^•^NO) scavenging was quantified using the Griess reaction with sodium nitroprusside as donor in phosphate buffer (100mM, pH 7.4) [41].

Absorbances were measured using a Synergy HT multi-detection microplate reader (BioTek, Bad Friedrichshall, Germany) operated with Gen5™ software. Half-maximal effective concentrations (EC₅₀) were calculated using GraphPad Prism® software (version 8.4.2 for Windows).

#### 2.9.3. ^•^OH Scavenging

Hydroxyl radical (^•^OH) scavenging was evaluated using the deoxyribose degradation method [42], mixing fraction dilutions with potassium phosphate buffer (KH₂PO₄-KOH, 10 mM, pH 7.4), ascorbic acid (5 mM), iron (II) sulfate heptahydrate (FeSO₄· 7H₂O-EDTA, 188 mM), hydrogen peroxide (H₂O₂, 105 mM), and deoxyribose (28 mM).

Absorbances were measured using a Synergy HT multi-detection microplate reader (BioTek, Bad Friedrichshall, Germany) operated with Gen5™ software. Half-maximal effective concentrations (EC₅₀) were calculated using GraphPad Prism® software (version 8.4.2 for Windows).

### 2.10. Determination of the Sun Protection Factor (SPF) *in vitro*

Fractions were incorporated at a 1% concentration into a base cream formulated according to the Portuguese Pharmacopoeia [43]. SPF was determined in vitro by spectrophotometry (290–320 nm, 5-nm intervals) using the equation described by Mansur et al., (1986) [44].

## 3. Results and Discussion

### 3.1. Description of the new species

***Microseira calyptrata* sp. nov. G.S. Hentschke, G. Lopes & B. Soares** (Figs 1 and 2)

**Fig. 1.**
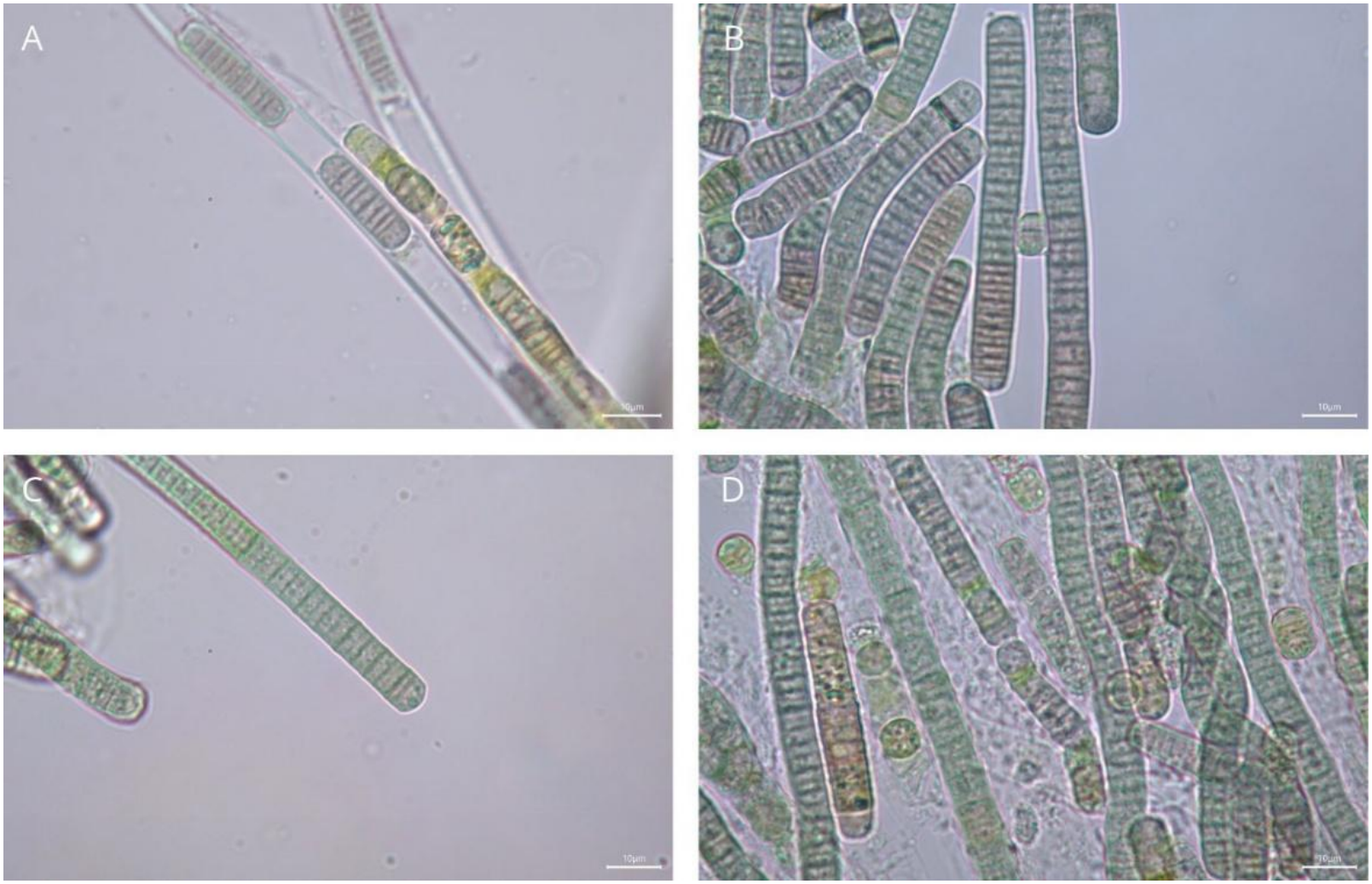
Light microphotographs of *Microseira calyptrata* sp. nov. strain LEGE 241717 showcasing morphology and reproductive features: (A) detail of a distinct, firm, colorless, and open sheath extending beyond the cylindrical trichome, with evident necridia formation; (B) densely aggregated vegetative filaments highlighting that the cells are significantly wider than long; (C) isolated filament showing a straight, isopolar trichome ending in a rounded apical cell with no visible calyptra; (D) general overview of the trichomes demonstrating a highly granular cytoplasm and developing hormogonia fragments. Scale bars = 10 µm.

**Fig. 2.**
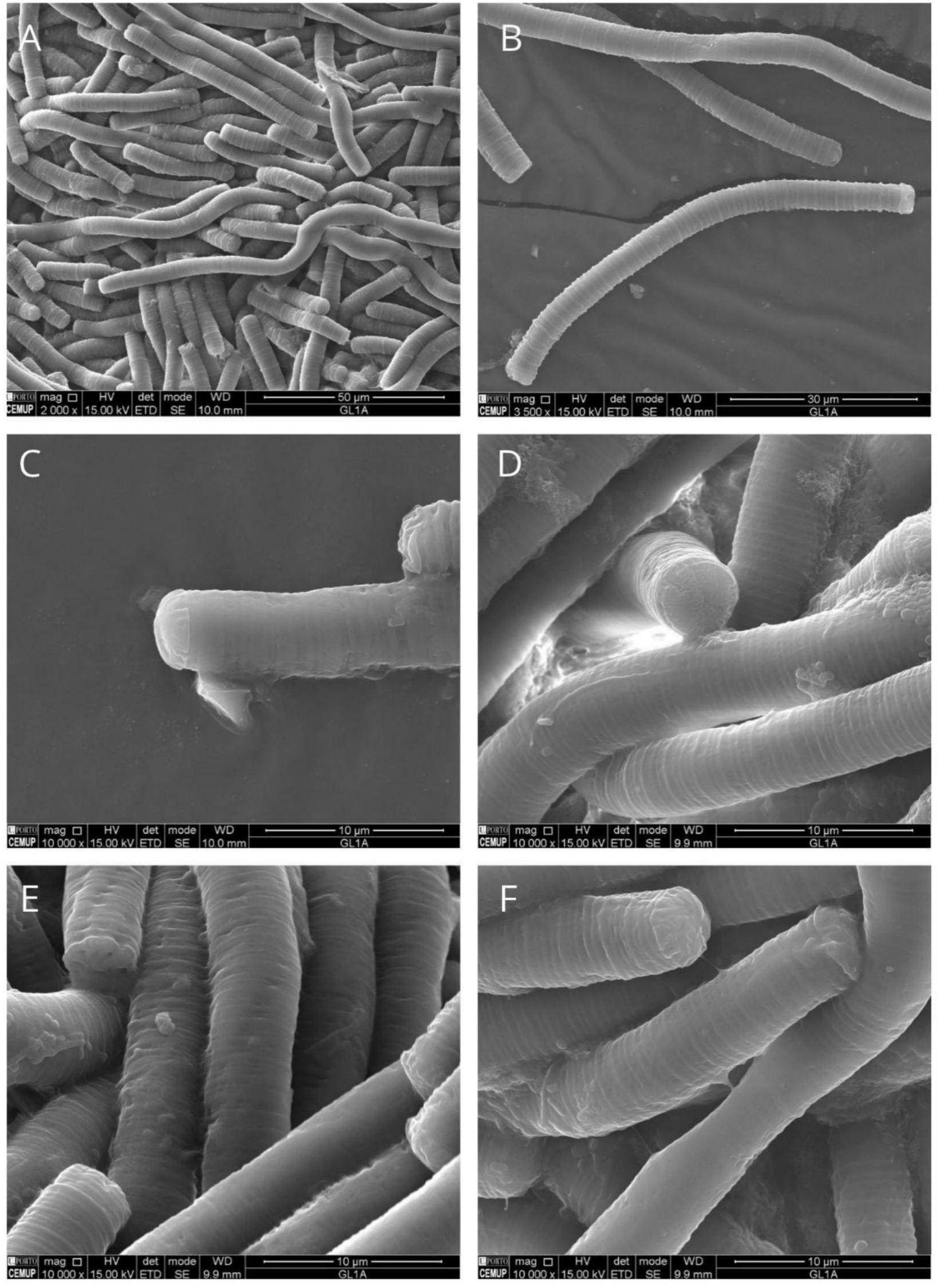
Scanning electron microscopy (SEM) microphotographs of *Microseira calyptrata* sp. nov. strain LEGE 241717 showing diagnostic morphological and surface features: (A) general overview of the dense, tangled mats of cylindrical, isopolar filaments; (B) isolated filaments highlighting the short and discoid cell arrangement; (C) high-magnification view of the apical region displaying a rounded terminal cell distinctly capped with the characteristic well-defined calyptra; (D–F) detailed views of trichome topography showcasing cells significantly wider than long, non-to-slightly constricted cross-walls, cell surface texture, and variations in terminal cell orientation. Scale bars: A = 50 µm; B = 30 µm; C–F = 10 µm.

Diagnosis: Differs from the other species of the genus by its narrower trichomes and the presence of calyptra.

Description: Solitary filaments forming dense, dark-green to brownish macroscopic mats. Not pseudobranched. Trichomes isopolar and straight, not attenuated at the ends, with calyptra (visible under SEM). Firm and colorless sheaths are present. Cells are discoid, significantly wider than long, not or slightly constricted at the cross-walls. Granules are present. Cell dimensions: 1–2 µm long; 5–7 µm wide. Reproduction by motile hormogonia.

Etymology: The specific epithet *calyptrata* is derived from the Ancient Greek “kalúptra”, meaning “veil”, “hood” or “covering”, referring to the specialized thickened structure observed on the apical cells of the trichomes.

Holotype: Collected from a biofilm on a rock surface in a thermal spring (water temperature > 40 °C) at Rio Caldo, Peneda-Gerês National Park (41.86250° N, 8.10654° W), in 2024 by Graciliana Lopes. Deposited in the University of Porto herbarium in a metabolically inactive state (lyophilized) under the code PO-T5294

Reference strain: LEGE 241717 (PRJNA1507536; genome PZ925071)

Habitat: Biofilm on a rock surface in a thermal spring (water temperature > 40 °C).

### *Emended description of Microseira* G. B. McGregor & B. C. Sendall

**Published in:** McGregor, G.B. & Sendall, B.C. (2014 ’2015’). Phylogeny and toxicology of Lyngbya wollei (Cyanobacteria, Oscillatoriales) from north-eastern Australia, with a description of Microseira gen. nov. Journal of Phycology 51(1): 109-119

Freshwater; thallus prostrate, forming a dense, woolly, greenish to blue-black mat of tightly aggregated filaments. Filaments straight to variously contorted, facultatively and infrequently pseudobranched. Sheath colorless, hyaline, when old distinctly lamellated (roughened) and colored, open at the apex. Trichomes isopolar, uniformly cylindrical, 5-70 µm wide; not or slightly constricted at the cross-walls. Cells discoid, 2.5–15x broader than long; contents large or finely granular, without aerotopes; apical cells rounded, with or without a calyptra. Reproduction by motile hormogonia formed by necridia.

**Habitat:** Freshwater river ecosystems, lakes, reservoirs, rock surfaces of rivers, freshwater channels in subtropical regions and thermal springs.

### 3.2. Taxonomical analyses

The strain *M. calyptrata* sp. nov. LEGE 241717 was studied using a polyphasic approach. *M. calyptrata* sp. nov. exhibits unequivocal differences that support its classification as a new species, clearly distinguishing it from *M. minor* and *M. wollei*. The first major distinction lies in its ecological setting and geographic origin: while *M. minor* and *M. wollei* inhabit benthic and cold or temperate freshwater ecosystems (such as rivers and lakes) in China, Australia, and the United States, *M. calyptrata* sp. nov. is thermotolerant, isolated from rock surfaces in the PNPG, Portugal, thriving in hot waters with temperatures exceeding 40 °C. The new species exhibits the smallest cell dimensions recorded for the genus. The trichome width in *M. calyptrata* sp. nov. is significantly narrower, measuring only 5–7 µm, in contrast to the 9.02–13.33 µm observed in *M. minor* and the robust dimensions of 30–48 (60) µm in *M. wollei*. The same pattern of miniaturization is evident in cell length, which is limited to 1–2 µm in the thermal species, differing considerably from the ranges of 3.12–7.70 µm and 4–9 (12) µm reported for *M. minor* and *M. wollei*, respectively. Additionally, the apical cell constitutes the most definitive taxonomic character for this new species. Unlike *M. minor* and *M. wollei*, which have rounded ends and are completely devoid of accessory structures, *M. calyptrata sp. nov.* exhibits a well-defined calyptra. It is important to note, however, that this calyptra is visible only via SEM and remains undetectable under conventional light microscopy. Finally, the cytoplasmic inclusions provide a striking visual contrast: the cellular content of *M. calyptrata* sp. nov. is characterized by the presence of large granules, in contrast to the finely granular appearance typical of the cytoplasm of *M. minor* and *M. wollei* (Table 1).

**Table 1.**
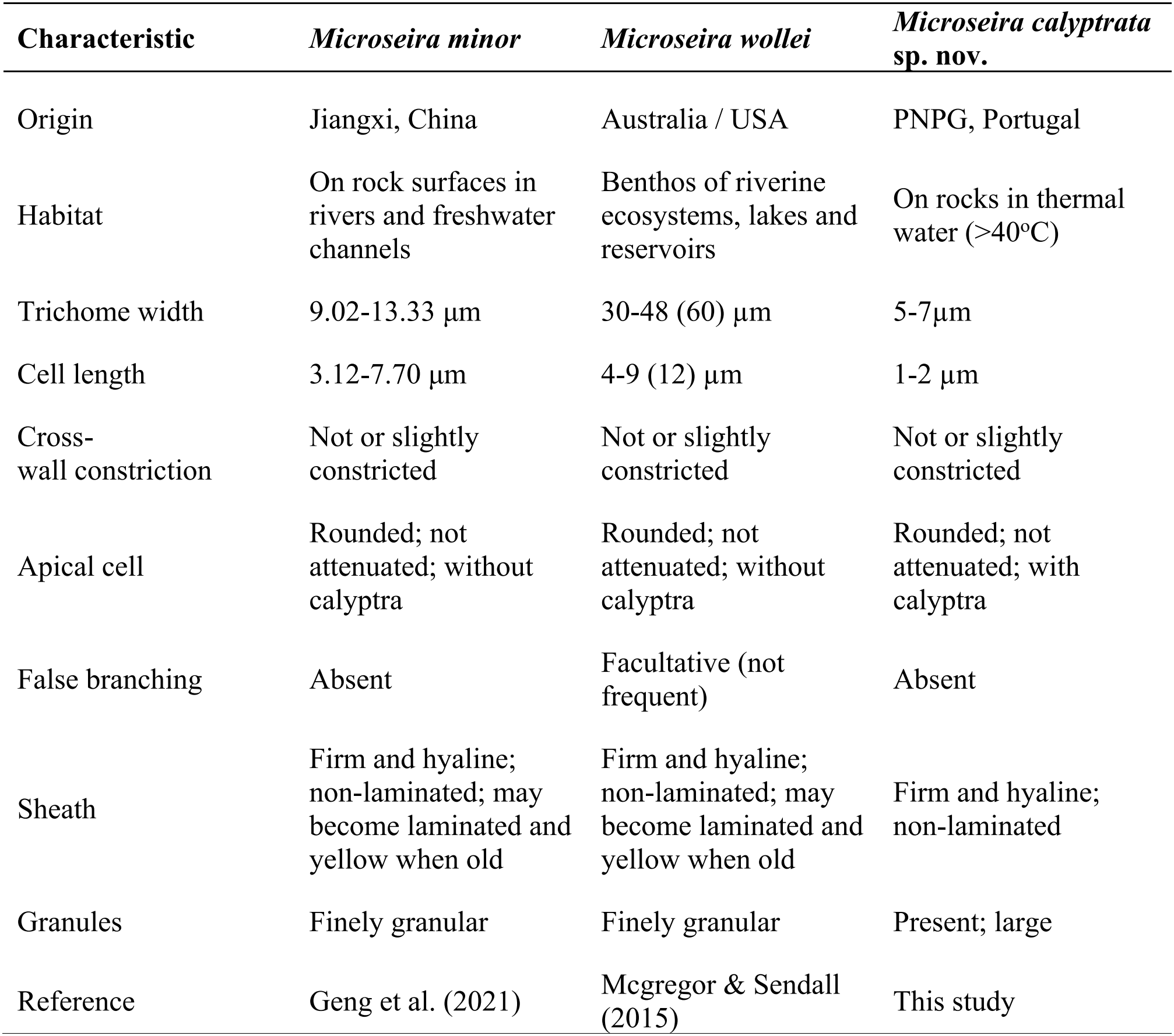
Morphological and habitat comparisons of *Microseira* species.

Regarding 16S rRNA gene phylogenetic analyses, both Maximum Likelihood (ML) and Bayesian Inference (BI) phylogenetic analyses (Fig 3) placed strain *M. calyptrata* sp. nov. LEGE 241717 within the *Microseira* cluster with robust support (ML = 99, BI = 1). However, the strain was phylogenetically divergent from the reference and representative strains of other species within the genus, namely *M. minor* (CHAB 4136) and *M. wollei* (YC0404, YC2010). This divergence is further supported by 16S rRNA gene sequence identity values (Table S2). The identity between LEGE 241717 and *M. minor* CHAB 4136 was only 94.9%, while identity values with *M. wollei* strains YC0404 and YC2010 were 96.0% and 95.9%, respectively, confirming that LEGE 241717 represents a novel species within the genus *Microseira*. Identity values below 98.7% are strong indicatives that the compared strains belong to different species [45]. The phylogenomic analysis (Fig 3) confirms LEGE 241717 within the *Microseira* clade. The clustering and the low ANI values (86.2–88.3 %), confirm LEGE 241717 as a distinct species from the compared *Microseira* strains.

**Fig 3.**
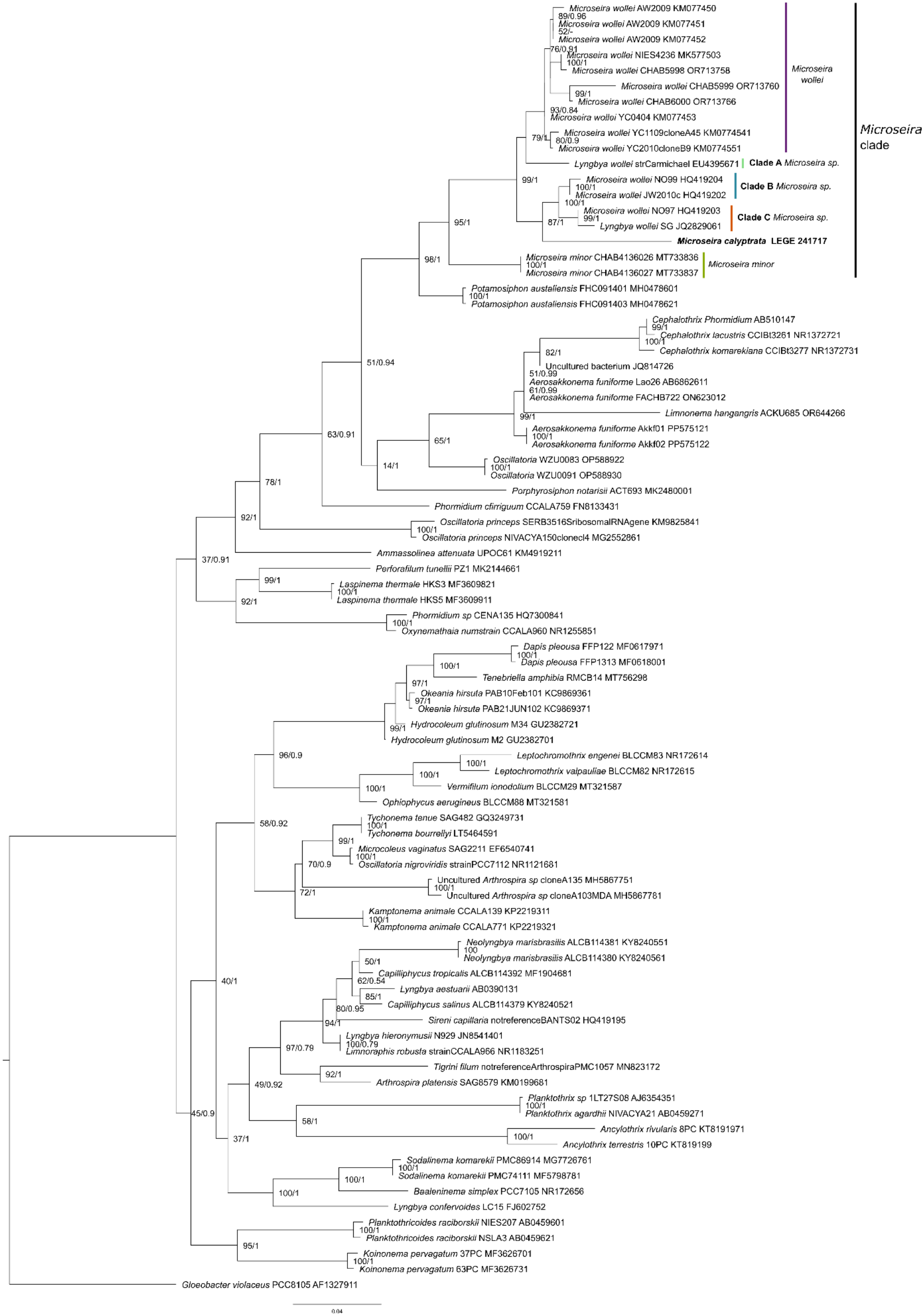
Bayesian interference and Maximum Likelihood phylogenetic tree based on 16S rRNA gene sequence, including *Microseira calyptrata* sp. nov. (bold) and related species.

Analysis of the secondary structures of the 16S–23S ITS region (Fig 4) revealed conformational differences between *M. calyptrata* sp. nov. and *M. minor* CHAB 4136 in the three helical domains analyzed. It is important to note that the model strain is *M. wollei*. However, due to the lack of characterization of its secondary structures in the 16S–23S ITS region, *M. minor* was used since this information is available in public databases.

**Fig 4.**
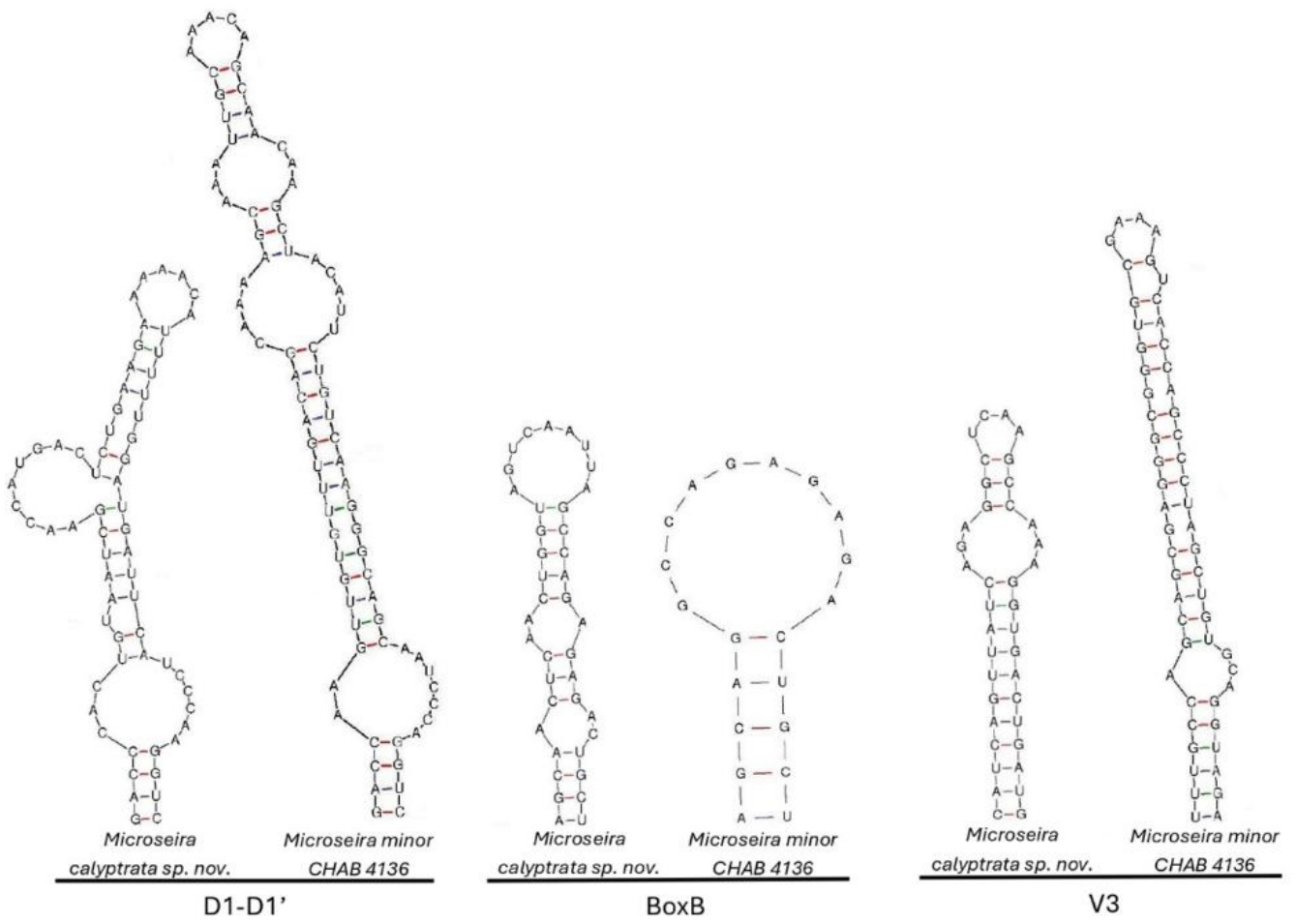
Predicted secondary structures of the 16S-23S ITS regions (D1-D1’, BoxB, and V3 domains) of *Microseira calyptrata* sp. nov. compared to *Microseira minor* CHAB 4136, showing clear structural differences supporting species-level separation.

In the D1–D1’ helix, *M. calyptrata* sp. nov. is distinguished by the unilateral basal bulge (UBB) features the nucleotide sequence 5’UCCCAA3’ opposing the sequence 5’CAC3’ In contrast, the UBB region in *M. minor* features the nucleotide sequence 5’AAUCCCA3’, opposing the sequence 5’AA3’ Crucially, the *M. calyptrata sp. nov.* transcript features a prominent lateral bulge on the 5’ side (5’AACCAUGAC3’) that is completely absent in the linear architecture of *M. minor*. This structural divergence is also reflected in the number of loops in this domain; while the D1–D1’ helix of *M. minor* exhibits two intermediate loops and one terminal loop, *M. calyptrata* sp. nov. adopts a more restricted conformation, presenting only a terminal loop.

The Box B domain exhibits an even more pronounced geometric and sequence differentiation. In *M. calyptrata* sp. nov., the Box B helix displays a structure characterized by mismatches across the stem. This configuration stands in contrast to *M. minor*, where the entire Box B region lacks intermediate complexity, however, opens into an expansively large terminal loop.

Finally, the V3 helical domain exhibits significant variations in sequence and length. *M. calyptrata* sp. nov. presents an intermediate loop followed by the terminal loop, whereas *M. minor* displays a mismatch in the basal region of the stem. In contrast, *M. minor* possesses a longer paired sequence that extends to the terminal loop.

These conformational insights from the ITS provide additional support for the taxonomic validation of *M. calyptrata* sp. nov. as a new, distinct taxon.

Considering the molecular, morphological, and ecological differences, LEGE 241717 is herein described as a new species of *Microseira*. Accordingly, an emended description of the genus is provided to accommodate the novel features exhibited by LEGE 241717.

In addition to these analyses, MALDI-TOF MS spectra showed consistent profiles across the four technical replicates. Prominent peaks were mainly observed at around 2,000, 4,000, 5,000, 9,000, and 11,000 m/z (Fig S1). These peaks may represent candidate diagnostic markers for the species; however, comparisons with other species of the genus are required for confirmation. To date, LEGE 241717 is the only *Microseira* strain for which MALDI-TOF spectra are available.

Although MALDI-TOF MS is a powerful tool widely used for microbial identification [46], it remains heavily underutilized in cyanobacterial taxonomy. Recently, however, it has proven highly valuable for distinguishing closely related cyanobacteria in polyphasic descriptions [47]. While direct identification is currently limited by the lack of cyanobacterial reference databases, comparative spectral analysis effectively differentiates major protein peaks. Crucially, this study provides the first MALDI-TOF MS spectra for the genus *Microseira*.

### 3.3. Cytotoxicity to Human Keratinocytes (HaCaT)

As a key step, *in vitro* cell culture assays were implemented as the first line of biological screening, eliminating the use of animal models. This is a more ethically responsible and sustainable approach, which has made it possible to establish the safety and biocompatibility of the fractions in a living cell system without resorting to *in vivo* assays, ensuring a highly controlled and predictive model.

Human epidermal keratinocytes (HaCaT cell line) were selected as a biological model, since these cells constitute approximately 90% of the human epidermis, representing the first line of defense against external environmental stressors and the cellular target for topically applied formulations [48].

The results obtained from the cell viability assay generally show excellent biocompatibility and an absence of cytotoxicity at the vast majority of the concentrations tested (Fig S2).

More specifically, HaCaT cells exposed to the acetonic fraction maintained significantly high viability rates after 24 and 48 hours of exposure, remaining well above the critical threshold of 70% recommended by ISO 10993-5:2009 for biological safety validation. At concentrations ranging from 12.5 to 100 µg mL⁻¹, cellular metabolic integrity remained virtually unchanged at both exposure times. However, a statistically significant reduction (*p*<0.05) in cells viability was observed only at the highest concentration tested (200 µg mL⁻¹) after 48 hours of exposure, where viability decreased to approximately 62%. The DMSO control validated the assay by inducing an expected severe decrease in cells viability (*p* < 0.01 and *p* < 0.0001).

At the same time, the aqueous fraction exhibited an equally promising cellular safety profile. During the first 24 hours, none of the concentrations induced cytotoxic effects, with cell viability levels remaining very close to or equivalent to those of the control, even at the maximum concentration of 200 µg mL⁻¹. Over the 48-hour period, the pattern of high biocompatibility persisted for concentrations between 12.5 and 100 µg mL⁻¹. Similar to what was observed with the acetonic fraction, a statistically significant decline (*p*<0.01) in cells survival was observed only at the concentration of 200 µg mL⁻¹ after a 48-hour period, reducing viability to approximately 55%.

Since values below 70% cross the threshold for cytotoxicity according to ISO 10993-5:2009 guidelines, these results point out 100 µg mL⁻¹ as the maximum safe working concentration for both fractions of *M. calyptrata* sp. nov. in future biological applications. Notably, 100 µg mL⁻¹ remains a remarkably high and robust concentration for the incorporation of active botanical ingredients in cosmetic formulations.

To put this biocompatibility profile into context, it is important to compare these results with the existing literature on phylogenetically closely related genera. Studies on marine strains of *Lyngbya* sp. have revealed marked cytotoxic effects and anticancer properties against breast cancer cell lines (MCF7) at low concentrations (5, 10, and 20 µg mL⁻¹) [49], as well as in neuronal cell lines (PC-12) across a concentration range of 100 to 1000 µg mL⁻¹ [50]. Additionally, specialized metabolites such as lyngbyalins, which are widely detected in the closely related genera *Moorea* and *Okeania*, have demonstrated severe cytotoxicity and anticancer effects in various cell lines [51]. In stark contrast to the acute toxicity exhibited by these marine strains at low doses, the high viability retained by HaCaT keratinocytes under the action of *M. calyptrata* sp. nov. highlights a promising functional differentiation, characterized by a wide safety margin in human skin cells.

This favorable profile of cellular tolerance is consistent with the data obtained on PCR screening for cyanotoxin detection, in which none of the four most common toxins were detected. This molecular safety signature finds a consistent parallel within the *Microseira* genus itself: while the species *M. wollei* is widely recognized in the literature for its ability to produce cylindrospermopsin [5], the species *Microseira minor* resembles our strain in that it does not produce any of the four conventional cyanotoxins [6].

Therefore, the absence of toxic profiles and the high biocompatibility demonstrated in keratinocytes reinforce the biological safety of *M. calyptrata* sp. nov., enhancing its biotechnological potential for the development of safe topical dermatological formulations.

### 3.4. Chemical characterization

#### 3.4.1. Pigments profile by HPLC-PDA

Chromatographic analysis of *M. calyptrata* sp. nov. strain presented a good chromatographic resolution (Fig 5), and a total pigment content of 285.87±0.41 mg per g of dry cyanobacteria fraction (DF) (Table 2). The biochemical profile is characterized by a significant amount of chlorophylls, which account for ∼78% of total pigments of this fraction, supplemented by a diverse variety of carotenoids and xanthophylls.

**Fig 5.**
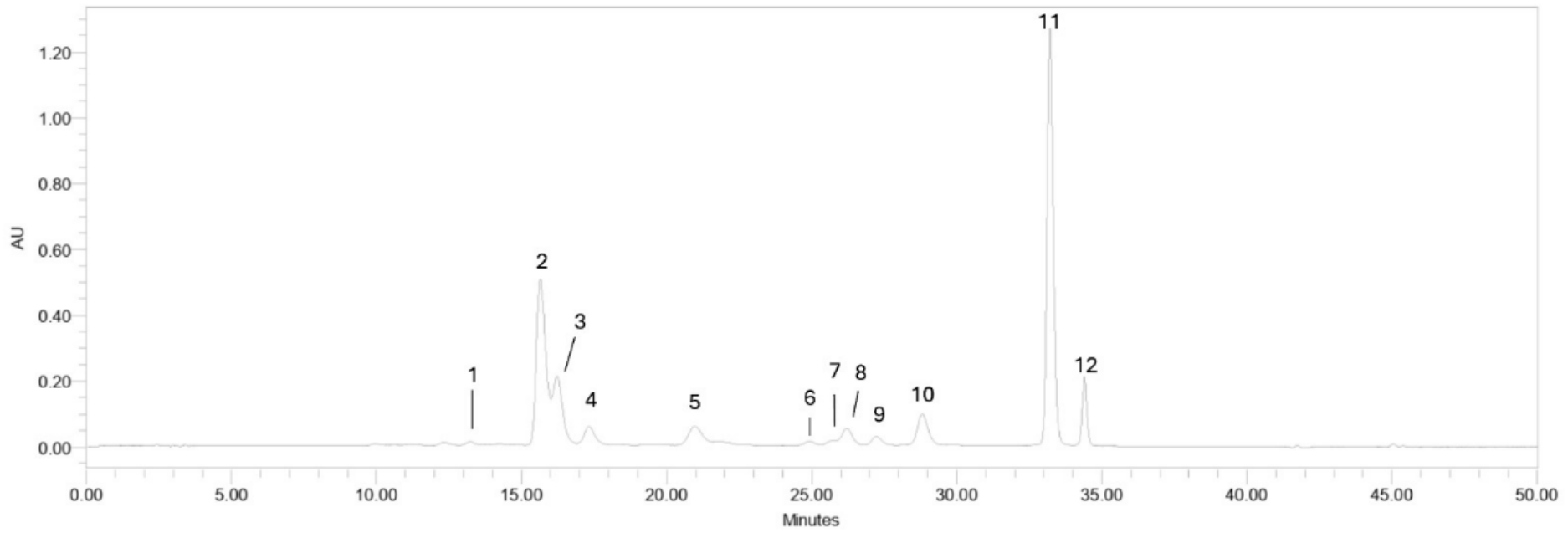
Carotenoid and chlorophylls profile of the acetonic fraction of *Microseira calyptrata* sp. nov. HPLC-PDA recorded at 450 nm. Lutein (1), Chlorophyll-*a* (2), Zeaxanthin (3), Chlorophyll-*a* derivative (4), Myxoxanthophyll (5), β-cryptoxanthin (6), Unidentified carotenoid (7), Echinenone (8), α-carotene (9), Unidentified xanthophyll (10), β-carotene (11) and Unidentified carotene (12).

**Table 2.** Carotenoid and chlorophylls profile of *Microseira calyptrata* sp. nov. LEGE 241717, determined by HPLC-PDA.

| **Peak** | **Compound** | **RT (min)** | **Concentration (mg g<sup>-1</sup>)** |  |
|  |  |  | Dry fraction | Dry biomass |
|---|---|---|---|---|
| **1** | Lutein | 13.20 | 0.48±0.08 | 0.02±<0.01 |
| **2** | Chlorophyll-*a* | 15.69 | 188.20±1.34 | 7.04±0.05 |
| **3** | Zeaxanthin | 15.68 | 6.20±0.18 | 0.232±0.01 |
| **4** | Chlorophyll-a derivate | 17.36 | 35.24±2.45 | 1.32±0.09 |
| **5** | Mixoxanthophyll | 21.12 | 2.68±0.15 | 0.10±0.01 |
| **6** | β-criptoxanthin | 24.81 | 1.06±0.09 | 0.04±<0.01 |
| **7** | Unidentified carotenoid | 25.89 | 3.79±0.14 | 0.14±0.01 |
| **8** | Equinenone | 26.16 | 2.80±0.10 | 0.11±<0.01 |
| **9** | α-carotene | 27.22 | 1.84±0.13 | 0.07±0.01 |
| **10** | Unidentified xanthophyll | 28.89 | 3.30±0.06 | 0.12±<0.01 |
| **11** | β-carotene | 33.10 | 35.51±0.16 | 1.33±0.01 |
| **12** | Unidentified carotene | 34.46 | 4.76±0.06 | 0.18±<0.01 |
| Total chlorophylls |  |  | 223.44±1.90 | 8.36±0.07 |
| Total carotenoids |  |  | 62.43±0.11 | 2.34±<0.01 |
| Total pigments |  |  | 285.87±0.41 | 10.69±0.02 |

Chlorophylls constitute the major group in this strain, totaling 223.44±1.90 mg g^-1^ DF. Chlorophyll *a* was the most abundant pigment, with a concentration of 188.20±1.34 mg g^-1^ DF. A chlorophyll-*a* derivative was also detected, at levels of 35.24±2.45 mg g^-1^ DF (Table 2).

The carotenoid group, composed by carotenes and xanthophylls, totaled 62.43±0.11 mg g^-1^ DF, with β-carotene being the most representative compound. Zeaxanthin was the dominant xanthophyll, with 6.20±0.18 mg g^-1^ DF, followed by equinenone (2.80±0.10 mg g^-1^ DF) and myxoxanthophyll (2.68±0.15 mg g^-1^ DF). Lutein and β-cryptoxanthin were minor components, with concentrations between 0.48±0.08 mg g^-1^ DF and 1.06±0.09 mg g^-1^ DF, respectively. Regarding carotenes, β-carotene constitutes the predominant compound (35.51±0.16 mg g^-1^ DF), followed by α-carotene (1.84±0.13 mg g^-1^ DF).

To date, references to cyanobacteria strains within PNPG are restricted to historical taxonomic inventories and phycological collection reviews, such as those compiled by [18,19]. These early studies focused exclusively on floristic cataloging and morphological identification. Consequently, the chemical and metabolic profiles of those reported strains remain entirely uncharacterized. In the absence of biochemical data, a direct comparison of pigment profiles with the strain examined herein is not possible, further highlighting the unique contribution and scientific value of our work.

The results obtained revealed a variety of compounds – rich in chlorophyll *a*, β-carotene and zeaxanthin – with antioxidant and photoprotective potential.

To place these findings into a broader biological context, these predominant pigments are frequently found in a variety of cyanobacteria, such as *Limnospira platensis* Santos & Hentschke (commonly known as Spirulina). The pigment profile of *L. platensis* shares the same biosynthetic pathway as other cyanobacteria. In this context, the profile of this cyanobacterium is notable for its abundance of pigments such as β-carotene and zeaxanthin [52]. In addition to these core components, *L. platensis* synthesizes a range of xanthophylls, amongst which mixoxanthophyll and equinenone are found in greater quantities [53].

When examining extreme habitats, this pigment matrix strongly resonates with profiles documented for specialized thermal-water strains. For instance, elevated levels of chlorophyll *a*, β-carotene and echinenone have been detected in the thermophilic species *Chlorogloeopsis fritschii*, alongside protective pigments including nostoxanthin, myxoxanthophyll, caloxanthin, zeaxanthin and canthaxanthin [54].

This specific thermal archetype is directly consistent with the results obtained for *Microseira calyptrata* sp. nov., which similarly exhibits a rich diversity of adaptive pigments common to other stress-resistant cyanobacterial species.

From a biochemical perspective, the individual mechanisms of these molecules explain their collective efficacy. Chlorophyll *a* is notable for its ability to scavenge free radicals *in vitro*, exhibiting greater antioxidant capacity than chlorophyll *b* in DPPH and ABTS assays [55]. Additionally, β-carotene acts as an efficient quencher of both ^1^O_2_ and the excited state of chlorophyll, providing a protective effect against photo-oxidative damage in the hydrophobic region of membranes [56,57]. On the other hand, zeaxanthin, as the more polar carotenoid, neutralizes radicals in the polar region of the phospholipid bilayer and provides photoprotection against damage caused by blue light [58]. Thus, the predominant presence of these pigments indicates the existence of an AOX defense system in the cell membrane and reinforces their potential as an active ingredient in formulations designed for photoprotection and to counteract free radicals.

#### 3.4.2. Phycobiliproteins and chlorophylls

Regarding PBPs and chlorophylls, this strain contains 104.41 µg mg⁻¹ DF of PE, 88.95 µg mg⁻¹ DF of PC and 13.25 µg mg⁻¹ DF of APC. This adds up to 206.60 µg mg⁻¹ DF of phycobiliproteins. On the other hand, the amounts of chlorophylls present in this fraction was lower, with 12.35 µg mg⁻¹ DF of total chlorophylls and 2.81 µg mg⁻¹ DF of chlorophyll *a* (Table S2).

Analysis of the aqueous fraction revealed a striking predominance of PBPs, with phycoerythrin (PE) emerging as the primary pigment at 104.41 µg mg⁻¹ DF, in contrast to the levels of residual chlorophyll *a* detected. This pigment polarization directly reflects the highly water-soluble nature of PBPs, thereby confirming the selectivity and molecular effectiveness of the aqueous extraction protocol. Overall, *Microseira calyptrata* sp. nov. exhibits a characteristically PE-rich profile following the clear hierarchical distribution of PE≥PC>>APC.

This specific PBP architecture strongly aligns with reports documented for closely related filamentous genera within the same taxonomic group, most notably *Lyngbya*. For instance, Sonani et al., 2014 [59] demonstrated that in *Lyngbya* sp. A09DM, PE is synthesized in vast superiority relative to PC, while APC remains restricted to minor baseline quantities. Given its high natural abundance, PE has been consistently prioritized in these related lineages for purification and functional evaluation, highlighting the strong industrial and biotechnological relevance of PE-rich *Lyngbya*-like strains as emerging bioresources.

Furthermore, this hierarchical distribution is highly consistent with the quantitative benchmarks reported in recent comparative literature. In a broad screening of cyanobacterial strains, the highest total PBP content was recorded in a *Lyngbya* sp. (127.01 mg g^-1^ DE), a pool that was heavily dominated by the PE fraction (51.07 mg g^-1^ DE), followed by PC (41.29 mg g^-1^ DE) and APC (34.65 mg g^-1^ DE) [60].

Remarkably, our strain significantly outperforms this literature benchmark by accumulating 104.41 µg mg⁻¹ DF of PE, a yield that is more than double the concentration previously reported for *Lyngbya* sp.

On the other hand, *M. calyptrata* sp. nov. exhibits different colorations. Macroscopic colonies appear brownish, whereas individual trichomes, when viewed under a microscope, reveal more greenish tone. This variation may result from the high concentration of PE, whose absorption spectrum masks the chlorophyll in the individual filaments.

#### 3.4.3. Total Phenolic content

Total phenolic content (TPC) was determined in both fractions (acetonic and aqueous). The results, expressed as milligrams of GA equivalents per gram of dry fraction (mg GAE g^-1^ DF), showed variations depending on the solvent used. The acetonic fraction had a higher TPC content (64.50 ± 3.62 mg GAE g^-1^ DF and 2.41 ± 0.14 mg GAE g^-1^ DW), while the aqueous fraction presented lower values (7.49 ± 0.06 mg GAE/g DF and 1.17 ± 0.01 mg GAE g^-1^ DW) (Table S3). These results are consistent with those previously obtained by Morone et al., (2024, 2025) [33,61], which reported higher TPC values in acetonic fractions compared to aqueous fractions in cyanobacteria.

To further contextualize these findings within related filamentous taxa, studies conducted on *Lyngbya* sp. demonstrated a total phenolic profile in acetonic fractions that closely mirrors the ranges obtained in the present study, with reported values spanning from 67.47 to 283.05 μg GAE g^-1^ of fresh weight [49]. Parallel to this, when evaluating hydrophilic fractions, literature indicates that *Lyngbya* sp. can also exhibit a notable presence of polar phenolics. For instance, it achieved the highest TPC among four evaluated strains in its water-soluble fraction, reaching 5.02 ± 0.20 mg GAE g^-1^ DW [60].

Additionally, when broadening the scope to thermal ecosystems, the capacity of hot-spring cyanobacteria to synthesize these metabolites stands out as a vital evolutionary adaptation. This is exemplified by methanolic extracts from the hot-spring cyanobacteria *Leptolyngbya* sp., which has been documented to achieve an exceptionally high phenolic content of 139 ± 1.2 mg GAE g^-1^ dry extract [62].

The use of this assay still faces critical challenges regarding specificity and standardization, as the reagent reacts with a wide range of non-phenolic substances that have reducing power. Studies show that more than 80 compounds, including proteins, thiols, vitamins, inorganic ions, nitrogenous bases, and even amino acids such as mycosporine, exhibit reactivity in the assay. This compromises the accurate quantification of TPC [63]. Additionally, the lack of uniformity in protocols and the absence of corrections for these interferents suggest that the method should be interpreted more as a measure of the antioxidant capacity or total reducing power of the sample, rather than a specific quantification of TPCs [64].

#### 3.4.4. Total sugars

Analysis of the total sugar content revealed that the strain contains 248.43 ± 8.07 mg GE per g of DF and 5.97 ± 0.19 mg GE per g of DW (Table S3). Because the aqueous fraction was obtained through the mechanical maceration of biomass, this detected carbohydrate yield directly reflects internal cellular pools rather than extracellular matrix secretions. Consequently, this carbohydrate profile comprises key intracellular sugars, such as glycogen [65], low-molecular-weight free sugars [66] and glycosylated secondary metabolites [67].

To put these yields into a broader comparative perspective, the strain accumulated approximately 0.9% DW in total carbohydrates. This value is markedly lower than the 8–12% DW typically reported for *L. platensis* [68] and the ∼10% DW observed in the hot-spring cyanobacterium *Thermosynechococcus* sp. CL-1 [69]. Furthermore, it stands far below the >70% DW achieved in Spirulina cultures specifically optimized for carbohydrate accumulation [70].

From a biochemical standpoint, these carbohydrate levels show a direct correlation with the robust antioxidant activity demonstrated by the aqueous fraction in the scavenging of O_2_^•−^ and ^•^ OH radicals. This functional link arises because intracellular carbohydrates are polyhydroxylated structures rich in -OH groups capable of donating free hydrogens to neutralize ROS [71]. Moreover, these findings strongly corroborate the genomic data obtained from antiSMASH, which mapped biosynthetic clusters targeted at glycosylated MAAs, specifically analogs of hexose shinorine and hexose palythine-serine.

Crucially, however, it must be noted that glycosylated MAAs are not free metabolic sugars, but rather small secondary metabolites bearing an integrated hexose moiety. Because the phenol-sulfuric acid assay non-selectively detects all carbohydrate components, including those locked within glycosides, the presence of these specialized photoprotective molecules can artificially inflate the apparent total sugar content. This overlapping detection introduces a subtle analytical interference that must be carefully accounted for when attempting to distinguish true primary sugars from complex secondary glycosides [72].

### 3.5. Biological Activities

#### Physiologic free radicals scavenging

##### 3.5.1. O_2_^•−^ Scavenging

In the O_2_^•−^ scavenging assay, the aqueous fraction exhibited an EC_25_ of 33.39 ± 1.98 µg mL^−1^ and an EC_50_ of 91.15 ± 6.63 µg mL^−1^, in contrast to the lack of activity observed in the acetonic fraction. It is also important to note that the aqueous fraction exhibited an EC_50_ approximately 3.6 times lower than the positive control (GA), which had an EC_50_ of 330 µg ml⁻¹, thus demonstrating the power of this fraction to scavenge this radical (Fig S3).

When benchmarking these findings against other stress-adapted cyanobacteria, a clear ecological trend emerges, as remarkable O_2_^•−^ scavenging efficacy appears to be localized exclusively within aqueous fractions. For instance, *Tolypothrix* sp., isolated from a Mexican volcanic lake, proved highly potent with an EC_50_ value of 53.75 µg ml⁻¹, while other strains from the same volcanic habitat also demonstrated a strong capacity to neutralize this radical, yielding EC_50_ values of 89.67 µg ml⁻¹ for *Drouetiella* sp., 94.66 µg ml⁻¹ for *Scytonema* sp., and 166.13 µg ml⁻¹ for *Nostoc* sp [73]. In contrast to the high performance of these volcanic lineages, the Italian thermal species *Tusconia apicata* exhibited a noticeably lower protective efficiency, reaching merely an EC_25_ value of 75.31 µg ml⁻¹ in its aqueous fraction and failing to cross the 50% inhibition threshold [74].

Placed within this extremophilic landscape, *M. calyptrata* sp. nov. demonstrates a highly competitive protective capacity, successfully bridging the potent thresholds of volcanic lineages and clearly outperforming other thermal counterparts like *T. apicata*.

Mechanistically, this marked divergence between solvent fractions strongly indicates that the strain’s biochemical armor against the superoxide anion resides within its polar metabolome, driven primarily by PBPs. As major water-soluble accessory pigments, PBPs, are widely recognized for their high antioxidant potential and ability to neutralize ROS. Gammoudi et al., (2019) [75] demonstrated that PC fractions isolated from cyanobacteria are extremely efficient free radical scavengers, exhibiting superoxide anion radical inhibition activities of 87.42% at 1 mg mL^-1^. In addition, PE – the most abundant pigment in the aqueous fraction – is described as a pigment with AOX activity, not directly through O₂^•⁻^ scavenging, but rather through its activity in the ABTS and DPPH scavenging assays [76]. This AOX profile is also consistent with that documented for the genus *Lyngbya*, which, despite the lack of O₂^•⁻^ scavenging data, exhibits a high capacity for scavenging other free radicals, such as DPPH [50].

However, it is important to highlight a crucial distinction that underscores the true value of our findings: while assays like DPPH are standard benchmarks, DPPH is a purely synthetic free radical that lacks biological and physiological relevance. Unlike these artificial testing models, the O₂^•⁻^ is a highly destructive, endogenously generated ROS directly involved in cellular oxidative stress cascades. Consequently, by demonstrating that the aqueous fraction of *Microseira calyptrata* sp. nov. actively and directly scavenges a major physiological radical like O₂^•⁻^, our work provides a biological validation of this strain’s true cellular protective potential compared to standard literature reports that rely on synthetic radical models.

#### 3.5.2. ^•^NO Scavenging

Regarding the scavenging of ^•^NO, the results observed were opposite to those of the O_2_^•−^ scavenging assay. The acetonic fraction proved to be more potent, with an EC_25_ of 39.216 ± 3.984 µg mL^−1^ and an EC_50_ of 88.108 ± 1.841 µg mL^−1^, whereas the aqueous fraction was unable to achieve 50% inhibition (Fig S3). It is also important to note that the acetonic fraction exhibited an EC_50_ approximately 5 times lower than the positive control (quercetin), which had an EC_50_ of 453.801 µg ml⁻¹, thus demonstrating the power of this fraction to scavenge this radical. This high-performance profile directly correlates with the HPLC-PDA profile, suggesting that the carotenoids present play a crucial role in mitigating ^•^NO.

This specific solvent-dependent behavior closely aligns with the literature for other extremophilic lineages. For instance, ^•^NO scavenging in extremophile strains was much more effective in acetonic extracts from strains isolated from a Mexican volcanic lake, which achieve IC₅₀ values ranging from 57.68 µg mL^−1^ (*Tolypothrix* sp.) to 101.23 µg mL^−1^ (*Drouetiella* sp.). Conversely, this protective efficacy decreases dramatically within corresponding aqueous extracts from the same cohort, where only *Tolypothrix* sp. manages to reach an IC_50_, at a much higher and less effective concentration of 1220.00 μg mL^−1^ [73]. An even more pronounced loss of hydrophilic activity is observed in the Italian thermal species *Tusconia apicata*, which fails to reach the IC₅₀ at all. Its aqueous extract reached only an IC₂₅ of 113.24 μg mL^−1^ [74].

On a structural and mechanistic level, these findings are well-supported by the distinct cellular localization of these hydrophobic pigments. Biophysical studies have revealed that under severe nitrosative stress conditions, β-carotene acts as a preferred target for NO-induced oxidation, being consumed at a significantly higher relative rate than classic lipophilic antioxidants such as tocopherols [77]. Furthermore, in membrane-mimicking liposome systems, β-carotene has been shown to be the most efficient scavenger of peroxynitrite (ONOO^-^). This is a highly relevant finding, as ONOO^-^ is a potent cytotoxic oxidant formed directly from the rapid reaction between ^•^NO and O₂^•⁻^ within cell membranes [78].

Parallel to this hydrophobic core protection, zeaxanthin operates as an effective AOX at the polar interface of the phospholipid bilayer. In its purified form, this xanthophyll demonstrates a potent *in vitro* capacity to directly scavenge ^•^NO, outperforming commercial reference compounds [79]. Ultimately, the documented ability of these major carotenoids to actively modulate endogenous ^•^NO production and bioavailability under stress conditions further reinforces the protective and multi-targeted efficacy of these pigments at the cellular level [80].

#### 3.5.3. ^•^OH Scavenging

The ^•^OH scavenging profiles varied among the fractions evaluated (Fig. S3). The aqueous fraction exhibited linear and dose-dependent antioxidant activity. It had an EC_25_ of 51.40 ± 4.36 µg mL⁻¹ and reached an EC_50_ of 224.61 ± 14.62 µg mL⁻¹. On the other hand, the acetonic fraction exhibited an initial scavenging capacity similar to that of the aqueous fraction (EC_25_= 31.81 ± 7.06 µg mL⁻¹). However, the activity reached a maximum inhibition of approximately 30% and then decreased. Due to this behavior, it was not possible to determine the EC_50_.

The superior radical-shattering efficacy of the aqueous fraction can be directly attributed to the high solubility and bioavailability of the strain’s polar metabolome, driven primarily by water-soluble PBPs and mycosporine-like amino acids (MAAs). Although ^•^OH has not been extensively quantified for hot-spring cyanobacteria, *Nostoc* sp. strain VKB02 from an Indian hot spring shows enhanced antioxidant defenses and production of shinorine, described as a strong free-radical scavenger, under UV–PAR stress [81]. In our isolate, the active biochemical contribution of such compounds is strongly supported by genomic mining, which successfully mapped intact MAA biosynthetic gene clusters. The radical-clearing efficiency of these specific metabolites has been recently validated through quantum-chemical density functional theory calculations, confirming the high intrinsic molecular capacity of shinorine to capture and neutralize free radicals [82].

Furthermore, this hydrophilic shield is heavily reinforced by co-extracted PBPs. For instance, Cherdkiatikul & Suwanwong, 2014 demonstrated that C-phycocyanin subunits have a greater ^•^ OH scavenging capacity than APC subunits, with the isolated β subunit exhibiting EC_50_ values of 129 ± 8 µg mL^-1^.

In contrast, the profile of the acetonic fraction stems from physicochemical limitations and solvent interference. Being a purely lipophilic fraction (rich in chlorophyll *a*, β-carotene, and zeaxanthin), its dispersion in the aqueous medium of the deoxyribose assay is limited. At higher concentrations, these hydrophobic pigments precipitate, no longer being available to react and scavenge free radicals. The ideal solvents for solubilizing the acetonic fraction would be acetone and DMSO; however, they cannot be used because of their significant interference, which limits the assessment of higher concentrations of the acetonic fraction due to low solubility [84].

### 3.6. Determination of the Sun Protection Factor in vitro

The *in vitro* spectrophotometric assessment of the SPF revealed that neither the aqueous nor the acetonic fraction of *Microseira calyptrata* sp. nov. exhibited significant photoprotective activity, with SPF values close to 1. Although genomic mining using antiSMASH suggested the presence of biosynthetic clusters with low similarity to mycosporins (MAAs) and carotenoids, the absence of a measurable SPF suggests that possibly the absolute concentration of these compounds in the fractions tested is below the threshold required to exert a macroscopic barrier effect against radiation. Additionally, it is important to note that Mansur’s method strictly evaluates the UV-B region, which means that secondary metabolites with absorption maximum predominantly shifted toward or extending into the UV-A spectrum—as is the case with some glycosylated MAAs like 7-O-(β-arabinopyranosyl)-porphyra-334, pentose-bound shinorine and hexose-bound porphyra-334 [85]—are not fully quantified by this methodology.

Despite the lack of measurable SPF, the strong radical-scavenging performance of both fractions highlights their potential relevance as complementary bioactive ingredients in photoprotective formulations. By mitigating oxidative stress generated during UV exposure, these metabolites may contribute to indirect cellular protection, reinforcing their value as sustainable bioproducts derived from a thermotolerant cyanobacterial bioresource.

### 3.7. Genomic mining

Among the identified clusters, a NRPS cluster was detected in NODE_14 (NODE_14_length_359767_cov_34.283254), region 2.1, spanning approximately positions 190,620–236,878 nt, with an approximate size of 46.3 kb. A prominent hydrophilic defense mechanism was revealed through a putative gene cluster dedicated to the biosynthesis of mycosporine-like amino acids (MAAs). MAAs are small, water-soluble molecules widely recognized as highly efficient natural sunscreens due to their strong absorption maximum in the UV-A and UV-B regions [86]. On a mechanistic level, these compounds exhibit great physicochemical stability under prolonged thermal and photo-oxidative stress [86]. Notably, the identified cluster exhibits low structural similarity to the well-characterized hexose-palythine-serine and hexose-shinorine biosynthetic pathways. This genomic divergence strongly suggests the presence of an alternative biosynthetic route or novel enzymatic machinery, potentially leading to the synthesis of structurally distinct MAA variants with altered photoprotective and antioxidant properties. Indeed, specialized variants such as the M-307 analog have demonstrated a significantly higher resilience to oxidative degradation than shinorine itself, exerting a dose-dependent antioxidant function that directly neutralizes proliferating reactive oxygen species (ROS) [86]. Beyond reflecting a unique evolutionary adaptation to solar radiation, this novel cluster represents a highly promising candidate for biotechnological bioprospecting, offering opportunities to discover innovative, highly stable bio-based UV filters for cosmetic and industrial applications. Crucially, the presence of this unique hydrophilic MAA cluster provides a strong genetic foundation for the ^•^OH scavenging capacity and dose-dependent antioxidant defense demonstrated by the aqueous fraction.

Complementing this water-soluble surface shield, the genome of *M. calyptrata* sp. nov. contains four independent clusters involved in terpene and lipid metabolism. The clusters were detected in NODE_17 (NODE_17_length_309202_cov_34.612890), regions 5.1 and 5.2, spanning approximately positions 172,560–193,381 nt and 219,950–241,863, with an approximate size of 20.8 kb and 21.9 kb, respectively. Another cluster was detected in NODE_19 (NODE_19_length_281807_cov_35.907181), region 7.1, spanning approximately positions 162,554–183,483 nt, with an approximate size of 20.9 kb. Finally, a cluster was detected in NODE_72 (NODE_72_length_87211_cov_35.222750), region 32.1, spanning approximately positions 36,939–57,871 nt, with an approximate size of 20.9 kb. The identification of key rate-limiting enzymes, such as phytoene synthase and polyprenyl synthetase, confirms the presence of the machinery necessary to orchestrate the production of diverse carotenoids. From a functional standpoint, the carotenoids synthesized via these pathways act as potent, highly efficient quenchers of oxygen singlet and peroxyl radicals [58]. As lipophilic molecules, these pigments are strategically distributed within the lipid bilayer to form a multi-tiered cellular defense system. For instance, β-carotene typically safeguards the inner core of the membrane, whereas more polar xanthophylls like zeaxanthin align themselves at the polar interface to maintain direct contact with the aqueous cytoplasm [58]. In the context of dermocosmetics, this synchronized, dual-phase shield (hydrophilic MAAs and lipophilic carotenoids) works synergistically to elevate skin resilience by dynamically modulating the cellular response to photo-induced degradation and deep UV-induced tissue damage. This genomic infrastructure directly mirrors the cell-free bioassay results, where the lipophilic acetonic fraction exhibited a highly potent and selective capacity to neutralize ^•^NO, reinforcing the hypothesis that these BGC-orchestrated carotenoids act as a primary line of defense against targeted nitrosative stress within the cellular membrane.

Beyond these classical photoprotective pigments, genomic mining revealed a complex hybrid cluster containing non-ribosomal peptide synthetase (NRPS), type I polyketide synthase (T1PKS), and NRP-metallophore domains, exhibiting marked structural similarity with the micropeptin K139 pathway. This cluster was detected in NODE_11 (NODE_11_length_400683_cov_34.172187), region 1.1, spanning approximately positions 160,947–238,707 nt, with an approximate size of 77.8 kb. Micropeptins are specialized secondary metabolites classified as cyclic depsipeptides belonging to the wider cyanopeptolin family, traditionally assembled via non-ribosomal peptide synthetase complexes [87]. Although the primary biological function of these compounds in nature is rooted in the potent and selective inhibition of serine proteases, with micropeptin K139 specifically acting as a robust inhibitor of thrombin and the FVIIa-sTF complex [88], they also carry ecotoxicological weight. In environmental science, these metabolites are frequently identified as key drivers of basal toxicity during cyanobacterial blooms, where they can induce acute mortality, anatomical malformations and localized locomotor dysfunction in aquatic microcrustaceans, often displaying cumulative toxic effects when co-occurring alongside microcystins [88,89]. However, when pivoted toward advanced cosmetic biotechnology, this exact enzyme-inhibiting capability offers a highly sophisticated therapeutic tool. By selectively halting serine proteases, these specialized depsipeptides can be topically utilized to slow down the enzymatic degradation of collagen, elastin, and other structural components comprising the skin’s extracellular matrix, offering an innovative pathway for anti-aging formulations.

The antiSMASH analysis further highlighted clusters associated with rare, structurally intriguing classes of natural products possessing significant cytotoxic and antimicrobial capabilities: hectochlorin and landornamide A. First, an NRPS-like/T1PKS cluster was detected in NODE_48 (NODE_48_length_139978_cov_35.753522), region 23.1, spanning approximately positions 22,456–68,510 nt, with an approximate size of 46.1 kb, showing distinct sequence similarities to the hectochlorin pathway, a cyclic lipopeptide originally isolated from the marine cyanobacterium *Moorea producens* (formerly *Lyngbya majuscula*) [90]. Hectochlorin is highly regarded for its potent antifungal activity against the human pathogen *Candida albicans* as well as devastating agricultural fungi, operating through a unique mechanism that induces cellular actin hyperpolymerization in a manner comparable to jasplakinolide [91]. This direct, targeted interference with cytoskeletal dynamics ultimately leads to cell cycle arrest at the G_2_/M phase, conferring profound cytotoxic properties against various human tumor cell lines [92]. Parallel to this, a RiPP cluster was detected in NODE_45 (NODE_45_length_153267_cov_35.353478), region 22.2, spanning approximately positions 68,178–92,842 nt, with an approximate size of 24.7 kb. This revealed a proteusine/class-II lantipeptide cluster reminiscent of the landornamide A pathway. Landornamide A is a natural peptide displaying rare antiviral properties [93]. Originally discovered by awakening “silent” (osp) biosynthetic genes in *Kamptonema sp.* PCC 6506, this proteusin-subfamily metabolite has demonstrated an uncommon ability to successfully inhibit infections caused by the lymphocytic choriomeningitis virus (LCMV) in mammalian cellular models [93].

Rounding out this dense secondary metabolome, the analysis successfully identified a T1PKS cluster with high structural alignment to cylindrocyclophanes D, E, and F and it was detected in NODE_32 (NODE_32_length_204493_cov_35.081140), region 16.1, spanning approximately positions 34,581–79,857 nt, with an approximate size of 45.3 kb. These compounds belong to a remarkably rare and chemically challenging class of natural products known as [7,7]-paracyclophanes. Found almost exclusively within specialized cyanobacteria such as *Cylindrospermum licheniforme*, these molecules have garnered widespread attention in organic synthesis and pharmacology due to their unique symmetric architectures and pronounced cytotoxicity against resistant tumor lines [94]. What makes cylindrocyclophanes unique to biochemists lies in their assembly line, which relies on an unusual type I PKS mechanism that executes a highly precise head-to-tail dimerization of an alkyl resorcinol intermediate [95].

Finally, an independent NRPS type 1 cluster exhibiting homology to endopyrroles A and B was was detected in NODE_45 (NODE_45_length_153267_cov_35.353478), region 22.1, spanning approximately positions 15,886–65,172 nt, with an approximate size of 49.3 kb. In a natural environment, endopyrroles A and B are cyclodepsipeptides produced exclusively during the mutualistic symbiosis between the endofungal bacterium *Mycetohabitans rhizoxinica* and its fungal host, *Rhizopus microsporus*. This association acts as a cryptic environmental trigger. Under specific stress conditions, such as high salinity within the fungus, previously silenced biosynthetic pathways are activated on the bacteria. Although it has been demonstrated that endopyrroles lack direct cytotoxic or antimicrobial activity and are not essential for fungal reproduction or the reestablishment of the symbiosis, the strong evolutionary conservation of these clusters across various endophytic fungal lineages suggests a relevant functional role that remains to be elucidated [96]. Notably, a BlastP analysis on NCBI of the complete biosynthetic core (mapped in *M. calyptrata sp. nov.*) revealed the complete absence of this pathway in any other cyanobacterium characterized in the literature or present in the database. Since the exact biological function of this biosynthetic cluster remains to be determined, future research will be essential to elucidate its physiological role in this lineage. Thus, this study describes, for the first time, the occurrence of this biosynthetic cluster in the *Cyanobacteria* domain, highlighting the genomic uniqueness of this thermotolerant strain.

Remarkably, despite the exceptional diversity of biosynthetic gene clusters discovered within the genome of *M. calyptrata sp. nov.*, all of these BGCs exhibit very low overall sequence similarity to the pathways archived in global reference databases. This profound genetic divergence is highly significant, likely reflecting a long-term evolutionary adaptation driven by the intense, selective environmental pressures, like elevated temperatures and continuous solar irradiance, characteristic of the thermal springs within the PNPG. Consequently, *M. calyptrata* sp. nov. stands not only as a taxonomically distinct entity but also as a highly valuable, genomic repository for entirely novel variations of thermostable secondary metabolites with biomedical and cosmetic potential.

### 3.8. Functional genes

Comparative proteomic profiling against related Oscillatoriales (*M. wollei*, *Aerosakkonema*, *Floridaenema*, and *Phormidium*) revealed a highly distinct and exclusive accessory pigment signature for the *Microseira* clade (Fig S4). While the basal metabolic core is universally conserved, *M. calyptrata* sp. nov. and its congeneric strains exclusively possess the *cpeR*, *cpeY*, and *cpeZ* genes, which are completely absent (<30% identity threshold) in all other evaluated genera. These exclusive genes encode the primary transcriptional activator (*cpeR*) and specialized lyases (*cpeY*, *cpeZ*) essential for intense phycoerythrin expression and correct chromophore attachment [97,98]. Furthermore, structural proteins for phycocyanin assembly (*cpcF*, *cpcG*) [99] and the phycoerythrin alpha subunit (*cpeA*) [100] exhibit high conservation (>50% identity) solely within *Microseira*. The exclusive retention of this complete regulatory and structural machinery directly explains the massive accumulation of phycoerythrin (104.41 µg mg⁻¹ DF) and phycocyanin (88.95 µg mg⁻¹ DF) in *M. calyptrata* sp. nov., providing the biochemical foundation for the robust radical scavenging capacity observed in its aqueous fraction.

## 4. Conclusions

This study successfully describes *Microseira calyptrata* sp. nov., a novel thermotolerant cyanobacterium isolated from the understudied thermal springs of the Peneda-Gerês National Park. Through a rigorous polyphasic approach, integrating morpho-ultrastructural analysis, 16S rRNA phylogeny, ITS secondary structure, and phylogenomics, this isolate is established as a new species, significantly expanding the ecological and geographic distribution of the genus *Microseira*. Crucially, this work bridges fundamental taxonomy with applied biotechnology. Genomic and molecular screening confirmed the complete absence of classical cyanotoxin pathways, a safety profile further validated by the excellent biocompatibility demonstrated in human epidermal keratinocytes (HaCaT). This intrinsic safety is paired with a highly specialized and resilient secondary metabolome. Proteomic profiling revealed an exclusive genetic signature (*cpeR*, *cpeY*, *cpeZ*) that drives a massive, disproportionate accumulation of phycoerythrin in the polar fraction, acting synergistically with a dense lipophilic shield composed of chlorophyll *a*, β-carotene, and zeaxanthin. Functionally, this dual-phase pigment architecture translates into a potent, multi-targeted physiological antioxidant defense. The water-soluble phycobiliprotein pool effectively neutralized superoxide anion and hydroxyl radicals, while the lipophilic carotenoid fraction selectively scavenged nitric oxide, demonstrating complementary protective roles against UV-induced oxidative and nitrosative stress. Furthermore, genomic mining mapped 13 distinct biosynthetic gene clusters – including pathways for MAAs, rare depsipeptides, and protective terpenes – highlighting an immense, untapped chemical diversity. Ultimately, *M. calyptrata* sp. nov. emerges not only as a valuable taxonomic addition but as a highly promising, safe, and sustainable biological resource. Its robust metabolic arsenal offers significant potential for the development of innovative, natural active ingredients for the dermocosmetic and biopharmaceutical industries.

## Acknowledgements

Graciliana Lopes thanks FCT for the financial support through the Scientific Employment Stimulus-Individual Call (https://doi.org/10.54499/2021.01768.CEECIND/CP1665/CT0007). The authors acknowledge the support of the i3S Scientific Platform Bioimaging, a member of the national infrastructure PPBI—Portuguese Platform of Bioimaging (PPBI-POCI-01-0145-FEDER-022122) for critical-point drying, with the assistance of Dalila Pedro. The scanning electron microscopy was performed at the Image, Microstructure and Microanalysis Unit (IMICROS), Scanning Electron Microscopy and X-ray Microanalysis Laboratory (LMEV), CEMUP, University of Porto, Portugal with the assistance of Daniela Silva. We also thank Célia Maria Gonçalves Soares and Raquel Pereira from the University of Minho for obtaining the MALDI-TOF MS profiles.

## Supplementary Figures Captions

**Fig S1.**
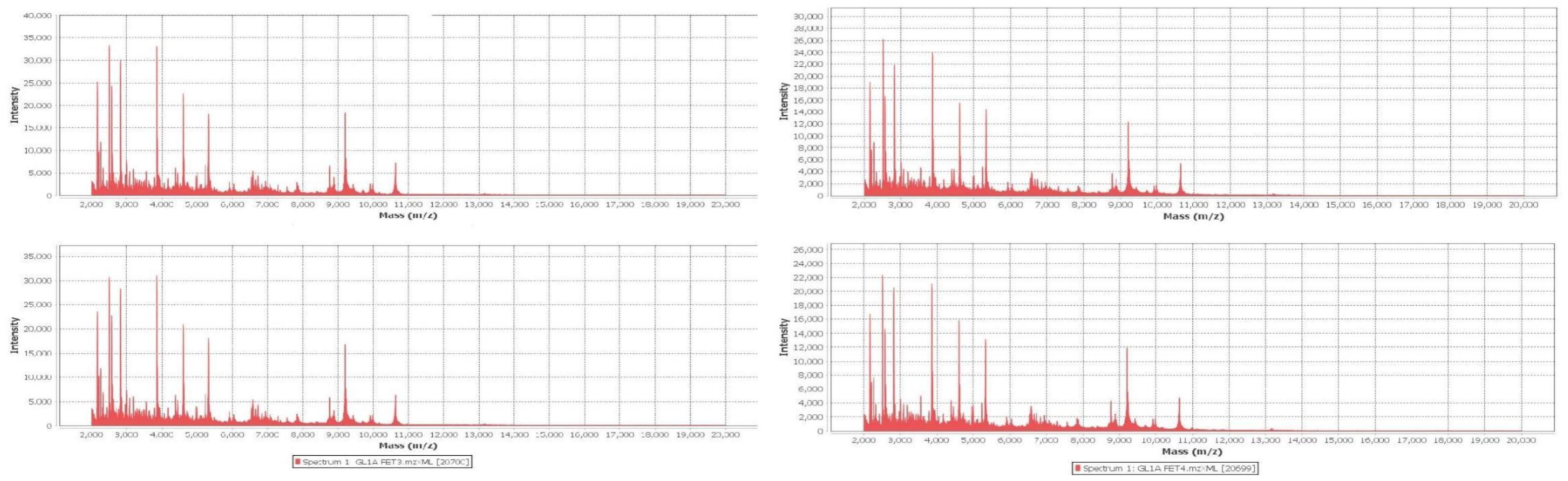
MALDI-TOF MS spectrum of *Microseira calyptrata* sp. nov. LEGE 241717, analyzed in quadruplicate.

**Fig S2.**
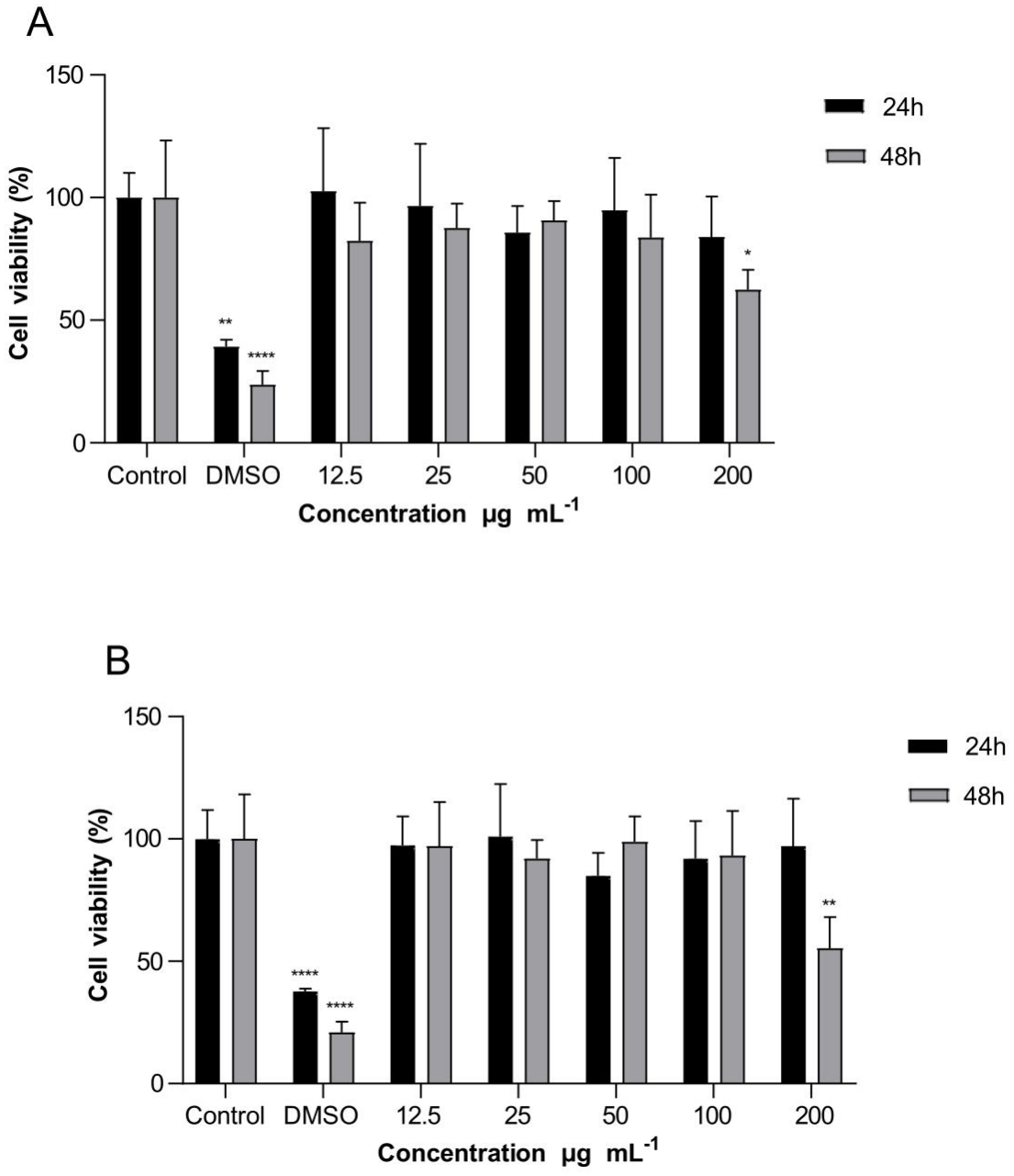
Viability of keratinocytes (HaCAT) after 24 h and 48 h of incubation with cyanobacteria acetonic (A) and aqueous (B) fractions at concentrations ranging from 12.5-200 µg mL⁻¹. Results are expressed as % of MTT reduction relative to the untreated control. Results are presented as mean ± SD of at least three independent experiments, performed in quadruplicate. Statistical differences are indicated at \**p*<0.05; \*\**p*<0.01; \*\*\**p*<0.001; \*\*\*\**p*<0.0001.

**Fig S3.**
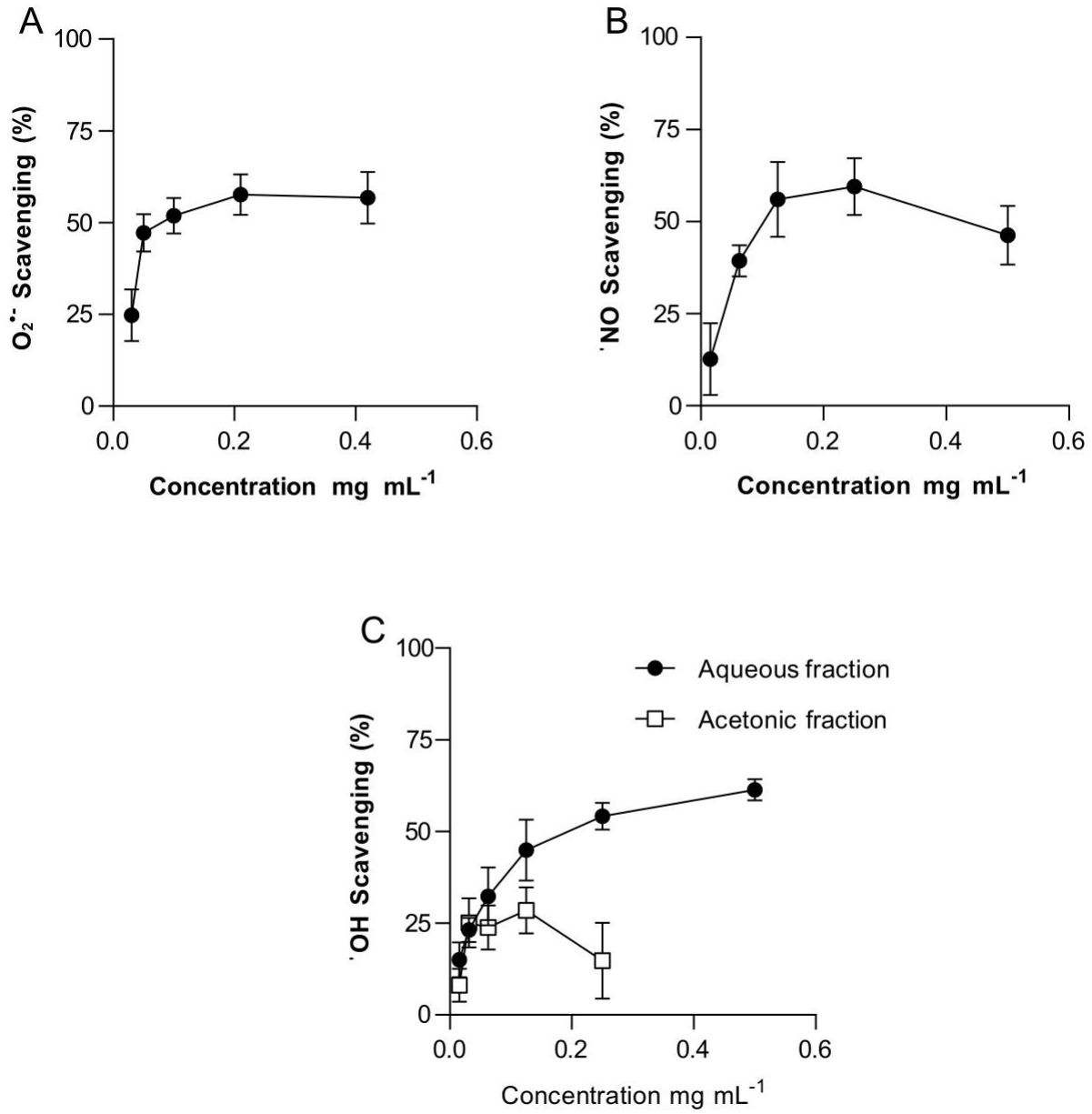
(A) Superoxide anion radical (O_2_^•−^) scavenging activity of aqueous fraction, (B) nitric oxide radical (^•^NO) scavenging activity of acetonic fraction and (C) Hydroxyl radical (^•^OH) scavenging activity of both fractions of *Microseira calyptrata* sp. nov. Values are expressed as the mean ± SD in mg mL^-1^ DF, of at least three independent experiments, performed in duplicate.

**Fig S4.**
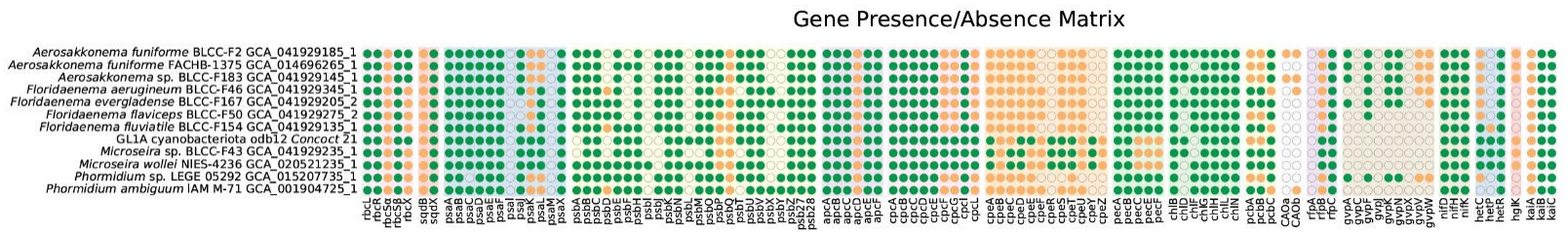
Comparative proteomic profile and functional gene presence/absence matrix of *Microseira calyptrata* sp. nov. (strain GL1A) and closely related non-heterocystous *Oscillatoriales* reference strains. Genomic data were translated into protein sequences and queried using *blastp* against a curated local database (minimum 70% coverage, E-value < 1 × 10^−10^). Color coding represents sequence identity ranges: green circles indicate high structural conservation (>50% identity); orange circles indicate low sequence similarity or evolutionary divergence (30–50% identity); and uncolored/empty circles indicate gene absence (<30% identity).

