## Supplementary tables for "Discovery of a new thermotolerant cyanobacterial bioresource from Peneda-Gerês National Park: antioxidant and UV-B defense traits of *Microseira calyptrata sp. nov*"

### Supplementary material

**Table S1.** Calibration curves (mg $mL^{-1}$) of standards used for the quantification of the different carotenoids and chlorophylls[1].

| Standards | Calibration Curve | $r^2$ | LOD | LOQ |
|---|---|---|---|---|
| **Lutein** | y = 83327993.1183x + 1378.8333 | 0.9998 | 0.00019 | 0.00058 |
| **Chlorophyll *a*** | y = 6071813.0490x + 19901.4677 | 0.9971 | 0.00418 | 0.01268 |
| **Zeaxanthin** | y = 86507689.8925x - 51378.2917 | 0.9996 | 0.00102 | 0.00308 |
| **β-criptoxanthin** | y = 27304790.2609x + 182545.4783 | 0.9998 | 0.00102 | 0.00309 |
| **Echinenone** | y = 75013851.8834x – 31327.0149 | 0.9962 | 0.00479 | 0.01452 |
| **β-Carotene** | y = 54734949.5968x – 58044.7500 | 0.9995 | 0.00145 | 0.00438 |

[1]LOD, limit of detection; LOQ, limit of quantification;

**Table S2.** Sequence similarity comparison of the 16S rRNA gene between *Microseira calyptrata* sp. nov. strain and its close related species and genera.

| | Strain | 1 | 2 | 3 | 4 | 5 | 6 | 7 | 8 | 9 | 10 | 11 | 12 | 13 | 14 | 15 | 16 | 17 | 18 | 19 | 20 |
|---|---|---|---|---|---|---|---|---|---|---|---|---|---|---|---|---|---|---|---|---|---|
| 1 | *Microseira wollei* AW2009 KM077452 | 100 | | | | | | | | | | | | | | | | | | | |
| 2 | *Microseira wollei* AW2009 KM077451 | 99,9 | 100,0 | | | | | | | | | | | | | | | | | | |
| 3 | *Microseira wollei* AW2009 KM077450 | 99,8 | 99,7 | 100,0 | | | | | | | | | | | | | | | | | |
| 4 | *Microseira wollei* NIES4236 MK577503 | 99,2 | 99,1 | 98,9 | 100,0 | | | | | | | | | | | | | | | | |
| 5 | *Microseira wollei* CHAB5998 OR713758 | 99,1 | 99,1 | 98,9 | 99,9 | 100,0 | | | | | | | | | | | | | | | |
| 6 | *Microseira wollei* CHAB5999 OR713760 | 98,3 | 98,3 | 98,1 | 98,0 | 97,9 | 100,0 | | | | | | | | | | | | | | |
| 7 | *Microseira wollei* CHAB6000 OR713766 | 99,3 | 99,2 | 99,1 | 98,9 | 98,8 | 98,9 | 100,0 | | | | | | | | | | | | | |
| 8 | *Microseira wollei* YC0404 KM077453 | 99,8 | 99,7 | 99,5 | 99,2 | 99,1 | 98,3 | 99,3 | 100,0 | | | | | | | | | | | | |
| 9 | *Microseira wollei* YC1109cloneA45 KM0774541 | 99,7 | 99,6 | 99,5 | 99,0 | 98,9 | 98,2 | 99,1 | 99,7 | 100,0 | | | | | | | | | | | |
| 10 | *Microseira wollei* YC2010cloneB9 KM0774551 | 99,5 | 99,5 | 99,3 | 98,9 | 98,8 | 98,1 | 99,1 | 99,8 | 99,7 | 100,0 | | | | | | | | | | |
| 11 | *Lyngbya wollei* strCarmichael EU4395671 | 97,9 | 97,9 | 97,7 | 98,2 | 98,0 | 96,8 | 97,7 | 98,2 | 97,9 | 98,0 | 100,0 | | | | | | | | | |
| 12 | *Microseira wollei* NO99 HQ419204 | 97,9 | 97,8 | 97,6 | 98,0 | 97,9 | 97,2 | 97,7 | 97,9 | 97,7 | 97,7 | 97,4 | 100,0 | | | | | | | | |
| 13 | *Microseira wollei* JW2010c HQ419202 | 98,2 | 98,1 | 97,9 | 98,3 | 98,2 | 97,2 | 98,0 | 98,2 | 98,0 | 98,0 | 97,7 | 99,7 | 100,0 | | | | | | | |
| 14 | *Microseira wollei* NO97 HQ419203 | 97,9 | 97,8 | 97,6 | 98,0 | 97,9 | 97,1 | 97,7 | 98,0 | 97,7 | 97,9 | 97,9 | 99,1 | 99,4 | 100,0 | | | | | | |
| 15 | *Lyngbya wollei* SG JQ2829061 | 97,2 | 97,1 | 96,9 | 97,3 | 97,2 | 96,4 | 97,1 | 97,3 | 97,1 | 97,2 | 97,3 | 98,3 | 98,6 | 99,2 | 100,0 | | | | | |
| 16 | *Microseira calyptrata* LEGE 241717 | 95,9 | 95,8 | 95,9 | 96,0 | 95,9 | 96,3 | 96,1 | 96,0 | 95,9 | 95,9 | 96,1 | 96,4 | 96,8 | 96,5 | 95,9 | 100,0 | | | | |
| 17 | *Microseira* CHAB4136026 MT733836 | 96,5 | 96,4 | 96,5 | 96,2 | 96,1 | 95,7 | 96,1 | 96,5 | 96,5 | 96,3 | 96,4 | 95,7 | 96,0 | 95,8 | 95,1 | 94,9 | 100,0 | | | |
| 18 | *Microseira* CHAB4136027 MT733837 | 96,5 | 96,4 | 96,5 | 96,2 | 96,1 | 95,7 | 96,1 | 96,5 | 96,5 | 96,3 | 96,4 | 95,7 | 96,0 | 95,8 | 95,1 | 94,9 | 99,9 | 100,0 | | |
| 19 | *Potamosiphon austaliensis* FHC091403 MH0478621 | 94,9 | 94,8 | 94,9 | 95,0 | 94,9 | 94,8 | 94,9 | 95,1 | 94,9 | 95,0 | 95,0 | 94,6 | 94,7 | 95,0 | 94,3 | 94,3 | 95,5 | 95,6 | 100,0 | |
| 20 | *Potamosiphon austaliensis* FHC091401 MH0478601 | 94,7 | 94,6 | 94,7 | 94,8 | 94,7 | 94,6 | 94,7 | 94,9 | 94,7 | 94,9 | 94,9 | 94,4 | 94,5 | 94,8 | 94,2 | 94,1 | 95,3 | 95,4 | 99,7 | 100,0 |

**Table S3.** Quantitative biochemical profile of the aqueous fraction of *Microseira calyptrata* sp. nov.[1]

| | Dry fraction (DF) | Dry biomass (DW) |
| --- | --- | --- |
| **Phycocyanin**[2] | 88.95 ± 0.65 | 21.37 ± 0.16 |
| **Allophycocyanin**[2] | 13.25 ± 0.05 | 3.18 ± 0.01 |
| **Phycoerythrin**[2] | 104.41 ± 0.71 | 25.09 ± 0.17 |
| **Total PBPs**[2] | 206.60 ± 0.47 | 49.65 ± 0.11 |
| **Total Chlorophylls**[2] | 12.35 ± 0.97 | 2.97 ± 0.23 |
| **Chlorophyll *a***[2] | 2.81 ± 0.15 | 0.67 ± 0.04 |
| **Total Sugars**[3] | 0.25 ± 0.01 | 5.97 ± 0.19 |
| **TPC**[4] | 31.19 ± 0.25 | 7.49 ± 0.06 |

[1] Values are expressed as Mean ± Standard Deviation of at least two determinations performed in duplicate; [2] µg $mg^{-1}$ of DF or DW; [3] mg of glucose equivalents (GE) per gram of dry fraction; [4] miligrams of galic acid equivalents (GAE) per gram of dry fraction.
